# CoVEvoAgent: linking a quantitative protein language model to traceable LLM reporting for SARS-CoV-2 genomic surveillance

**DOI:** 10.64898/2026.12.17.774799

**Authors:** Xiaobin Xu, Yihao Wang, Yiyang Shen, Shounan Yang, Yichang Chen, Xue Zhang, Wenyi Zhao, Binbin Zhou, Ji Cao, Yan Lou, Qiaojun He, Zhan Zhou

## Abstract

Genomic surveillance of fast-evolving viruses generates sequences far faster than their functional consequences can be interpreted. Surveillance claims often lack traceable numerical support: protein language models (PLMs) predict mutation effects without report-level auditability, and reporting systems retrieve evidence without auditing numerical claims. We therefore propose CoVEvoAgent, a surveillance system for SARS-CoV-2 with three components: CoVEvo, a sequence-only PLM; an external evaluation layer; and a traceable reporting layer. Built on ESM2-650M, CoVEvo is trained in two stages: domain-adaptive pretraining (DAPT), then supervised fine-tuning (SFT). We collected 17.4 million spike sequences and 29,051 deep mutational scanning (DMS) labels. After DAPT, zero-shot ProteinGym binding correlation rose from −0.018 to 0.440. After SFT, CoVEvo achieved within-target Spearman correlations of 0.666 for receptor binding, 0.671 for protein expression and 0.165 for antibody escape. At the external evaluation layer, embedding distances correlated with titer-derived serological distances at 0.575 after SFT. At the reporting layer, the single agent retrieves numerical evidence and abstains when support is absent; 99.8% of numerical claims were tool-traced in the tool-guarded condition, and all 12 guarded briefs stated required abstentions. CoVEvoAgent is a trustworthy AI system and evaluation framework grounded in real-world genomic surveillance: it integrates sequence-based prediction, independent external validation and claim-level traceability into one workflow, and delivers a ranked, source-linked shortlist for phenotypic follow-up.

## 1 Introduction

RNA viruses can accumulate substitutions at antigenic sites faster than those substitutions can be characterized. Influenza A (Smith et al. 2004), human immunodeficiency virus type 1 (HIV-1) (Burton and Hangartner 2016), and severe acute respiratory syndrome coronavirus 2 (SARS-CoV-2) (Starr et al. 2020, 2022) illustrate the same gap: sequencing detects a variant within days, whereas its effects on receptor binding, protein stability and antibody recognition are measured one assay at a time.

SARS-CoV-2 has caused more than seven million reported deaths and continues to circulate endemically (WHO 2026), and its antigenic evolution has been unusually rapid (Markov et al. 2023): successive Omicron sublineages, from BA.1 to BA.5, XBB and JN.1, replaced one another within months (Carabelli et al. 2023; Rambaut et al. 2020), each carrying substitutions in the receptor-binding domain (RBD) that reduced neutralization by convalescent and vaccine-elicited sera (Cao et al. 2022a,b; Wang et al. 2023; Liu et al. 2024; Wang et al. 2024). This escape is concentrated in the RBD (Greaney et al. 2021a,b; Starr et al. 2022), which binds angiotensin-converting enzyme 2 (ACE2) to initiate entry (Lan et al. 2020) and is the principal target of neutralizing antibodies (Walls et al. 2020; Greaney et al. 2021a). Substitutions in the receptor-binding motif can therefore weaken antibody binding while preserving receptor affinity (Starr et al. 2020, 2022), and the domain is both the focus of antigenic surveillance and a compact, experimentally tractable unit (Starr et al. 2020, 2022). Human coronavirus epitope analyses show that cross-reactive epitopes coexist with variant-specific escape, supporting conserved-epitope targeting for broad-spectrum antibodies (Zhang et al. 2024). At the host level, single-cell multi-omics resolves distinct transcriptional reprogramming and clonal dynamics in antiviral immunity across cell types, tissues and disease states (Zhang et al. 2026). The pandemic also produced the data needed to study it quantitatively: 17,439,965 spike protein sequences in GISAID (Global Initiative on Sharing All Influenza Data) (Khare et al. 2021; Shu and McCauley 2017), a time-resolved RBD corpus spanning 2019–2025, deep mutational scanning (DMS) labels for ACE2 receptor binding, RBD protein expression and antibody escape on three backgrounds (Starr et al. 2020, 2022), and serological maps covering 47 antigen pairs (Wilks et al. 2023).

A test case for this question needs three ingredients: natural variation for domain adaptation (Khare et al. 2021; Shu and McCauley 2017), functional labels for supervised fine-tuning (Starr et al. 2020, 2022), and serology independent of those labels for validation (Wilks et al. 2023). SARS-CoV-2 provides all three within one protein system, at the highest available density and completeness. We therefore use the SARS-CoV-2 RBD as the test case.

Protein language models (PLMs) learn representations from natural sequence variation and link sequence context to protein-level phenotypes (Lin et al. 2023). Pretrained on large protein corpora with a masked-language objective, they support zero-shot variant-effect and fitness prediction (Meier et al. 2021; Notin et al. 2023), and their embeddings are a common input to supervised DMS models (Han et al. 2023; Nie et al. 2025); applied to spike, an unmodified ESM-2 recovers structural and antigenic constraints without training (Lamb et al. 2026). These models are generic, however: they are pretrained on protein families at large, not on the RBD’s own sequence distribution, and they carry no assay-specific supervision. For SARS-CoV-2, DMS supplies that supervision for ACE2 receptor binding, RBD protein expression and antibody escape (Starr et al. 2020, 2022); domain adaptation and supervised fine-tuning then specialize the representation for the RBD.

Three lines of work are relevant. First, unsupervised evolutionary models such as EVEscape (Thadani et al. 2023) combine a generative model of mutation fitness with structural accessibility and physicochemical dissimilarity, require no antibody-specific labels, and can rank escape for antibodies that have not been profiled; their weakness is that the score is nearly null on single-antibody deep mutational scanning (−0.026 in our reproduction). Second, supervised multi-task models buy breadth instead: MLAEP (Han et al. 2023) uses nine heads to predict the direction of ACE2 binding and escape from eight antibodies, covering an antibody panel without quantitative regression, and E2VD (Nie et al. 2025) incorporates antibody heavy and light chains into an evolution-driven framework, which gives it the strongest absolute accuracy on its own multi-antibody panel, with an area under the receiver operating characteristic curve (AUC) of 0.871. Supervised models also extend to variant-level fitness: CoVFit adapts ESM2 to genotype–fitness and immune-escape data and ranks future variants carrying up to fifteen mutations from spike sequence alone (Ito et al. 2025), although its target is relative effective reproduction number rather than assay-level RBD phenotypes. Third, population and lineage models link mutations to later variant frequency or population growth: Maher et al. and Obermeyer et al. associate mutations with subsequent circulation (Maher et al. 2022; Obermeyer et al. 2022), and CoVerage combines country-wise lineage-frequency dynamics with antigenic and evolutionary scores to nominate potential variants of interest almost three months before World Health Organization (WHO) designation (Norwood et al. 2025). A parallel line predicts mutation sites rather than effects: TEMPO samples evolutionary paths from a phylogeny of spike sequences and uses a transformer to estimate which sites will acquire substitutions, without assigning their functional consequences (Zhou et al. 2023). Standardized benchmarks evaluate zero-shot predictors across 217 assays and 696,311 single substitutions (Notin et al. 2023).

Two 2026 studies extend these lines. PRIME applies position-stratified validation to a domain-adapted PLM on the SARS-CoV-2 RBD and reports binding and expression at unseen sites (Gibson et al. 2026). DeepCoV combines DMS phenotypes, evolutionary sequence and epidemiological data to forecast lineage dominance one month ahead (Yang et al. 2026b). PRIME covers the position-holdout protocol; DeepCoV targets population spread. Neither reports antibody escape, serological validation or artifact-level numerical provenance. Each approach solves one part of the problem—label-free prediction, antibody breadth, variant-level fitness or lineage-level surveillance—but none combines within-target quantitative assessment with an audit of the numerical claims in the reports built on it.

A further issue appears when computational analyses become surveillance reports (Ji et al. 2023). A number can be correct while omitting its data window, sequence coverage or uncertainty (Brito et al. 2022; Collins et al. 2024), and an apparently precise interpretation may depend on an undocumented decision rule. Linking claims to retrievable evidence (Lewis et al. 2020; Min et al. 2023) makes these problems inspectable. Here, traceability means that each numerical claim can be traced to the numerical output, metadata and decision rule that produced it, so a reporting component must be evaluated on numerical support, evidence provenance, information coverage and appropriate abstention (Gao et al. 2023; Rashkin et al. 2023). BioSecBench-Surveillance tests whether large language models (LLMs) infer a surveillance pipeline from raw data, and evidence-grounded assistants retrieve database evidence and flag unsupported statements (Bhasin et al. 2026; Sokolova et al. 2025). Other systems also expose surveillance evidence: GenSpectrum Chat for natural-language database queries (Chen and Stadler 2023), CVRW for literature-grounded variant-risk assessment (Yang et al. 2026a), and ViroBioTree for node-cited protein-evidence reports (Lai et al. 2026). Their evidence units are query results, retrieved sentences and annotation nodes, but they do not audit each number in a synthesized brief against the computational artifact that produced it. A surveillance system has to state which question each output answers, and how far that answer can be trusted.

Here we propose CoVEvoAgent, a surveillance system with three components: CoVEvo, a sequence-only PLM; an external evaluation layer using serological and population data; and a traceable reporting layer (Fig. 1a). We asked whether a domain-adapted sequence model can rank RBD substitutions accurately enough, within each antigenic background, to triage observed variation before assays catch up. We built CoVEvo in two stages: domain-adaptive pretraining (DAPT) on 968,154 natural RBD sequences, then supervised fine-tuning (SFT) on a 29,051-label corpus. The external evaluation layer uses serological data to test whether the model’s embeddings reflect antigenic distances, and population data to test whether its scores track observed variant expansion. A reporting layer carries the result to a user with 99.8% of numbers tied to a source. The contribution is an evaluation-centred system: a domain-adapted model supplies quantitative assessments, independent serological and population data delimit where those assessments hold, and a reporting layer makes every delivered number traceable. The analysis is organized around one operational decision: which observed RBD substitutions deserve functional follow-up before assays are available. We first describe the framework of the CoVEvo model, then test the score along the path a user would need to trust it: within-assay fitness accuracy; performance against existing methods on a shared split; the complementary gains from DAPT and SFT; the prediction of variant expansion from sequence; the connection between CoVEvo’s embeddings and real-world immunity; and the traceability of surveillance briefs under the reporting layer. The output is a triage decision with explicit scope and provenance; spread forecasting and calibrated antigenic displacement are separate tasks.

**Fig. 1.**
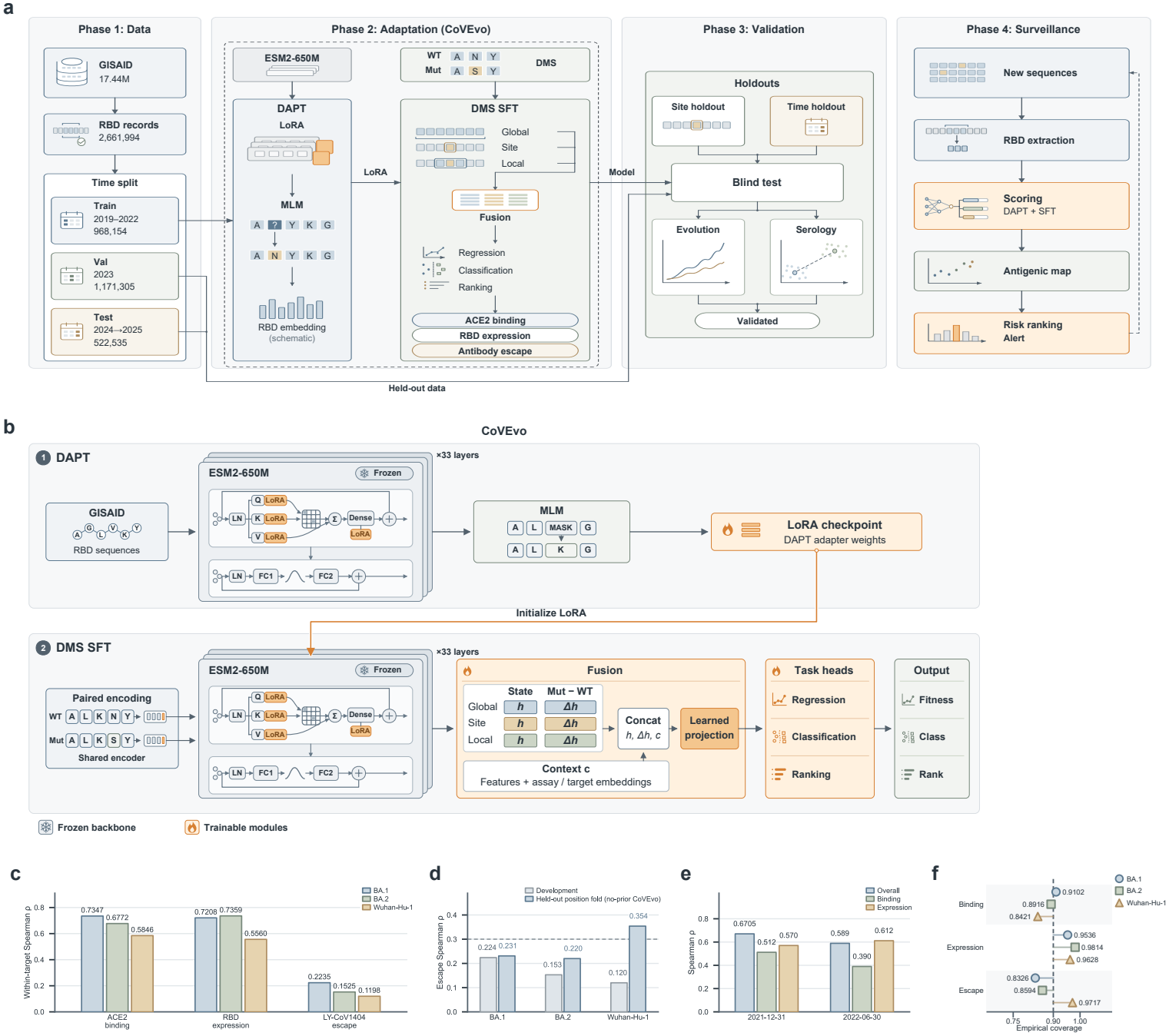
Framework, primary performance and evaluation checks. **a**, Study overview linking sequence resources, functional assessment, external evaluation and reporting. The 2,661,994 windowed RBD records (968,154 adaptation, 1,171,305 temporal-validation, 522,535 test; Table S1). **b**, CoVEvo model trained in two stages: domain adaptation followed by shared wild-type/mutant encoding and assay-specific assessment. **c**, CoVEvo (no label-derived priors) within-target Spearman correlations for ACE2 receptor binding, RBD protein expression and single-antibody (LY-CoV1404) escape in BA.1, BA.2 and Wuhan-Hu-1. Values and assay macro-averages are given in Results. The full ProteinGym benchmark is in Fig. S2a. **d**, Escape endpoint of the later position fold (0.231, 0.220 and 0.354) against the development split (0.224, 0.153 and 0.120) on the same three backgrounds. **e**, Historical CoVEvo-prior functional evaluations without an escape assay: December 2021 (overall 0.671; binding 0.512; expression 0.570) and June 2022 (overall 0.589; binding 0.390; expression 0.612). **f**, Empirical split-conformal coverage for the released checkpoint (validation split for calibration, test split for evaluation; *α* = 0.10) at the nominal 90% level across nine assay groups (range 0.833–0.981; mean 0.912).

## 2 Results

### 2.1 The framework of CoVEvo model

CoVEvo is the sequence-only model trained in two stages. It maps observed RBD sequences to assay-specific assessments. CoVEvo-prior, the same architecture with label-derived site features, is the benchmark; CoVEvo-panel, which adds antibody features, is a separate antibody-aware model used only for the 22-condition panel (Greaney et al. 2021a,b; Starr et al. 2021a,b; Dong et al. 2021). The development resource comprised 17,439,965 spike protein sequences from GISAID (Global Initiative on Sharing All Influenza Data) (Khare et al. 2021; Shu and McCauley 2017) and 18,495,667 metadata records from the 2019 novel coronavirus resource (RCoV19) (Song et al. 2020; Zhao et al. 2020), spanning December 2019 to July 2025. After quality control and RBD extraction (Methods), 2,661,994 RBD records remained, and the corpus was partitioned into three non-overlapping windows. The adaptation window (December 2019–December 2022) contained 968,154 RBD records, temporal validation (January–December 2023) contained 1,171,305 and the test window (January 2024–July 2025) contained 522,535. We use haplotype to mean one distinct sequence at the stated scope: an RBD haplotype for perplexity and a full-spike haplotype for the antigenic map. Within the development data, we split by position rather than by substitution: 164 positions for training, 20 for validation and 17 for testing, so every substitution at a position belongs to exactly one partition, and the 2024–2025 window was never used for training. Evaluation used 2,716 held-out labels (per-assay and per-background counts in Methods and Supplementary Methods S2). The windows are lineage-disjoint: their dominant lineages do not overlap. The adaptation window is dominated by Delta (30.7%) and BA (49.6%), temporal validation by XBB.1.5 (25.2%) and EG.5 (14.2%), and the test window by JN.1 (47.7%), KP.3.1.1 (15.3%) and XEC (8.5%). A time-calibrated phylogeny of 10,841 tips (Sagulenko et al. 2018) is clock-like: root-to-tip *r* = 0.917, 0.0048 substitutions per site per year and *R*^2^ = 0.840. Collection date is therefore a usable proxy for evolutionary distance. Later windows therefore test transfer to new lineages rather than interpolation within one. The window composition and the time-calibrated phylogeny are shown in Fig. S1.

CoVEvo answers one question: what does a substitution do to the RBD? We score three assays because they cover the three functional axes that determine whether a substitution can spread: ACE2 receptor binding (receptor engagement), RBD protein expression (folding and surface presentation), and antibody escape (immune recognition). The escape assay uses one monoclonal antibody (LY-CoV1404) (Westendorf et al. 2022), so the endpoint is single-epitope escape. The backbone is ESM2-650M (Lin et al. 2023), kept frozen (Fig. 1b). Stage 1, DAPT, adapts it to RBD sequences by masked-language modeling (MLM) training with low-rank (LoRA) adapters (Hu et al. 2022): 15% of RBD tokens are masked, the adapter has rank 8, only 0.93% of parameters are trainable, and the corpus is 968,154 RBD sequences from December 2019–December 2022. Stage 1 yields ESM2-650M plus a LoRA adapter: an RBD-adapted encoder that scores a substitution by its pseudo-log-likelihood ratio (PLLR) relative to the reference, without any DMS label. Stage 2 keeps that encoder and adds a shared wild-type/mutant encoder and three assay heads, trained on a 29,051-label DMS corpus from the BA.1, BA.2 and Wuhan-Hu-1 backgrounds (23,286 training labels after filtering; Methods); the adapter and heads are trained while the backbone stays frozen. The released artifact is the adapter plus the heads, and every CoVEvo prediction in this paper comes from that bundle. The two stages are trained separately, which lets us attribute the gain to adaptation versus supervision (Section 2.4). The time-split corpus and the two-stage design therefore set up three tests: whether the final model predicts substitutions within each assay, how it compares with existing methods on a shared split, and what each training stage contributes.

### 2.2 CoVEvo predicts fitness with high accuracy

We begin by asking whether the score is accurate enough to rank candidates, and whether that accuracy survives a change of background. Pooled correlations across backgrounds can inflate accuracy and hide background-specific failure, so we evaluated every assay within each background and set the three label-derived site features (site total escape, site maximum escape and a key-escape-site flag) to zero; we refer to this as the no-prior condition. The three backgrounds are three DMS libraries built on the Wuhan-Hu-1, BA.1 and BA.2 RBD backbones with the same assay format. Because a substitution can interact with backbone substitutions, the same mutation may have different effects; we therefore evaluate within each background and do not pool for the primary analysis. Values are Spearman correlations between predicted and measured DMS values (Starr et al. 2020, 2022) for the 2,716 held-out measurements. Unless stated otherwise, three-value series are reported in the order BA.1, BA.2 and Wuhan-Hu-1. Binding correlations were 0.735 (BA.1), 0.677 (BA.2) and 0.585 (Wuhan-Hu-1); expression correlations were 0.721, 0.736 and 0.556 (macro-averages over the three backgrounds: 0.666 and 0.671). Escape correlations were 0.224, 0.153 and 0.120 (0.165). CoVEvo therefore predicts binding and expression well enough to rank substitutions within a background (0.556–0.736), while escape is much weaker (0.120–0.224) and supports only coarse prioritization (Fig. 1c). The ancestral Wuhan-Hu-1 background is the hardest for binding and expression (0.585 and 0.556), whereas the Omicron backgrounds are higher (binding 0.677–0.735, expression 0.721– 0.736). Escape is the endpoint of a single antibody (LY-CoV1404), so the series measures one epitope. The full external benchmark is in Fig. S2a (Notin et al. 2023). Binding and expression are accurate enough to rank candidates within a background; escape is a single-epitope flag, read at the resolution the assay supports.

We ran four checks on the primary values: a different position split, a different antibody panel, historical evaluations and interval calibration (Fig. 1d–f; Table S3). First, a later position fold excluded the 87 positions that had appeared in any development-era test split and retrained the primary model on the lockbox training positions (Table S12). On the held-out test positions, binding was 0.660 (0.621/0.649/0.709), expression 0.542 (0.583/0.584/0.458) and escape 0.231/0.220/0.354. Relative to the development split, binding was essentially unchanged (0.666 to 0.660), expression attenuated (0.671 to 0.542) and escape was higher (0.224/0.153/0.120 to 0.231/0.220/0.354). Second, the antibody-aware panel model (CoVEvo-panel; 29 features, including an 11-antibody epitope-distance vector; Methods) was evaluated on the 22-condition panel (19 monoclonal antibodies and 3 cocktails) and averaged 0.036 (range −0.162 to 0.242; Table S3). The 22-condition panel used CoVEvo-panel, not the LY-CoV1404 head; its mean 0.036 shows no cross-antibody gain, and the primary escape endpoint remains single-antibody. Third, the December 2021 and June 2022 CoVEvo-prior historical evaluations reported overall correlations of 0.671 and 0.589 without escape assays. Their assay composition differs from the per-assay panels, so they are reported as a range alongside the primary values. Fourth, split-conformal coverage (Angelopoulos and Bates 2023; Lei et al. 2018; Gibbs and Candès 2021) for the released checkpoint was 0.833–0.981 (mean 0.912) at the nominal 90% level, variable across assay groups. Together, the checks show that the escape range survives a different position split, that the 22-condition panel does not transfer, and that conformal coverage varies by assay group.

### 2.3 CoVEvo performs better than existing methods

Within-target accuracy is the relevant comparison for a ranking tool, and on that comparison CoVEvo leads the re-scored predictors for binding and expression. Published comparisons often pool correlations across backgrounds, so we recomputed each method inside each background on a shared position-holdout split, with the same positions held out for every method, and recorded the protocols each study covers (Fig. 2a; Table 1). EVEscape uses a pre-pandemic model and reports strain-level serology (*ρ* = 0.81, *n* = 21); MLAEP uses a random split, relates landscape to sampling date and reports its own pseudotyped virus neutralization test/homogeneous time-resolved fluorescence (pVNT/HTRF) assays; E2VD reports variant sites only; CoVEvo’s serological validation uses the Wilks and Wang panels (Wilks et al. 2023; Wang et al. 2024). On that split, CoVEvo’s binding correlations were 0.735 (BA.1), 0.677 (BA.2) and 0.585 (Wuhan-Hu-1); expression correlations were 0.721, 0.736 and 0.556; escape correlations were 0.224, 0.153 and 0.120 (Table S6; means in Fig. 2d). The pooled escape correlation of MLAEP, a published multi-task escape predictor (Han et al. 2023), was 0.704 in our recomputation but did not translate into within-target ranking (0.04, −0.06 and 0.04), and its Wuhan binding correlation was −0.52; the single-antibody aggregate of EVEscape, an unsupervised evolutionary model (Thadani et al. 2023), was −0.026. The comparison separates protocol coverage from accuracy: the four approaches cover different protocols (Table 1), and on the one protocol on which all can be scored, CoVEvo has the highest within-target correlation. That advantage is what allows the score to serve as a comparator-backed triage step. Full comparator panels are in Fig. S5a–c.

**Fig. 2.**
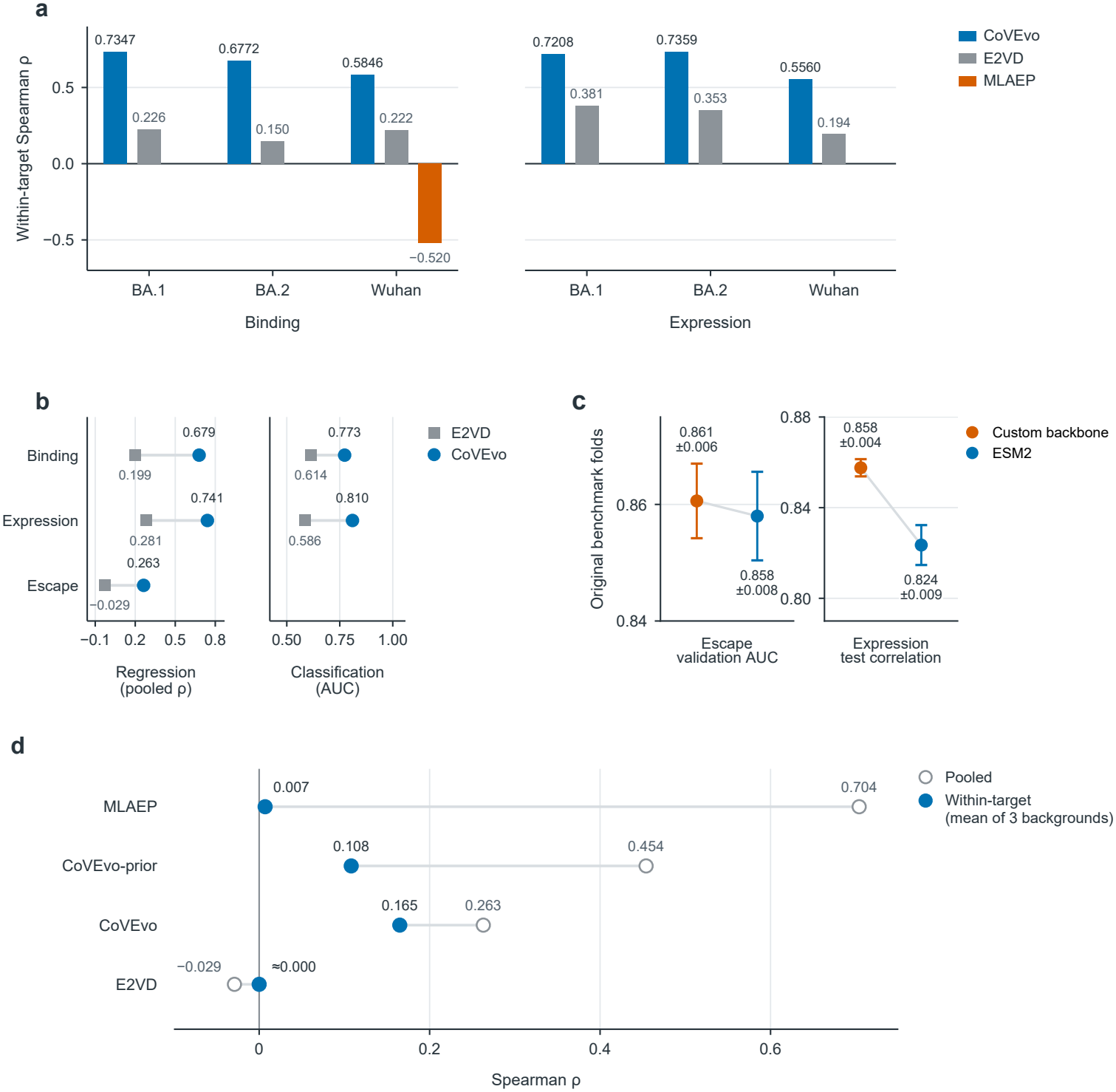
Benchmark comparisons and the effect of pooling. **a**, Within-target comparison of CoVEvo with E2VD and MLAEP for ACE2 binding and RBD expression, where available (Thadani et al. 2023; Han et al. 2023; Nie et al. 2025). Blank cells: not reported. **b**, Regression and classification endpoints. **c**, Backbone and reproduction controls on the comparator’s own benchmarks: ten-fold escape validation AUC and five-fold expression test correlation. Bars are the standard deviation across the comparator’s official folds. **d**, Pooled versus within-target escape correlation. Light points show pooled Spearman *ρ* and dark points the mean of the three within-target *ρ* values on the shared position-holdout split. Pooling mixes between-background scale differences with ranking skill.

**Table 1.** Protocol coverage across the four compared approaches. Protocols are as reported in the original publications; all four methods were also scored on the shared split (Section 2.3). CoVEvo is the sequence-only model.

| Approach | Position-holdout split | Zero-leakage future time windows | Emergence against GISAID frequency | External serological validation |
|---|---|---|---|---|
| CoVEvo (ours) | Yes | Yes | Yes | Yes |
| EVEscape | Not applicable | Yes | Yes | Yes |
| MLAEP | No | No | Partial | No |
| E2VD | No | No | Partial | No |

Output-format alignment matched the comparison at the task level (Fig. 2b). E2VD, an antibody-aware predictor (Nie et al. 2025) retrained under our regression and classification formats on the same split, gave pooled regression correlations of 0.199 for binding (within-background: 0.226, 0.150 and 0.222 across BA.1, BA.2 and Wuhan-Hu-1), 0.281 for expression (within-background: 0.381, 0.353 and 0.194) and −0.029 for escape (near zero on all backgrounds); CoVEvo gave pooled correlations of 0.679 for binding (within-background: 0.735, 0.677 and 0.585), 0.741 for expression (within-background: 0.721, 0.736 and 0.556) and 0.263 for escape (within-background: 0.224, 0.153 and 0.120); pooled classification AUCs were 0.614 and 0.586 for E2VD versus 0.773 and 0.810 for CoVEvo.

Two further checks asked whether the gap is a property of the backbone and whether pooled escape correlations overstate within-target performance. On the comparator’s own benchmarks (Fig. 2c), escape validation AUC was 0.861 for the custom backbone and 0.858 for ESM2 under ten-fold cross-validation; expression test correlations were 0.858 and 0.824 under five-fold cross-validation, and the binding custom-backbone arm was unavailable. The backbone control shows that the comparator’s custom backbone and ESM2 perform similarly on the comparator’s own benchmark, so the gap on our split is not explained by the backbone alone (Table S6). For the three methods with positive pooled correlations, pooled escape was higher than within-target escape (Fig. 2d): MLAEP’s pooled 0.704 fell to a mean within-target value of 0.007; CoVEvo-prior’s 0.454 fell to 0.108; and CoVEvo’s 0.263 fell to 0.165. Within target, CoVEvo had the highest escape correlation of the four methods. The rank reversal between pooled and within-target values is why the primary analysis uses within-target correlations. The backbone control therefore attributes the advantage to the full CoVEvo model. Historical prior-assisted runs, including two development iterations, are reported in Table S10.

### 2.4 CoVEvo’s DAPT and SFT drive complementary gains

A comparative advantage becomes actionable when we know which stage produced it, because that attribution determines what can be retrained for a new assay. We started with the question that must precede any functional claim: did domain adaptation learn RBD sequence structure at all? We compared held-out MLM perplexity (the model’s uncertainty over masked RBD tokens; lower is better) for raw ESM2 and the DAPT model on the temporal-validation and test windows (Fig. 3a). Perplexity fell from 16.00 to 1.06 on temporal validation and from 16.09 to 1.40 on test. The gain survived collapsing first-window unique RBD haplotypes (16.05 vs 1.13 and 16.09 vs 1.41) and appeared in all 20 most represented lineages of both windows. Because about 80% of temporal-validation and 74% of test records carried RBD haplotypes observed earlier, the haplotype-collapsed comparison is the stricter test. DAPT therefore learned RBD-specific sequence structure, which is the prerequisite for the functional gain that stage 2 tests (Table S2).

**Fig. 3.**
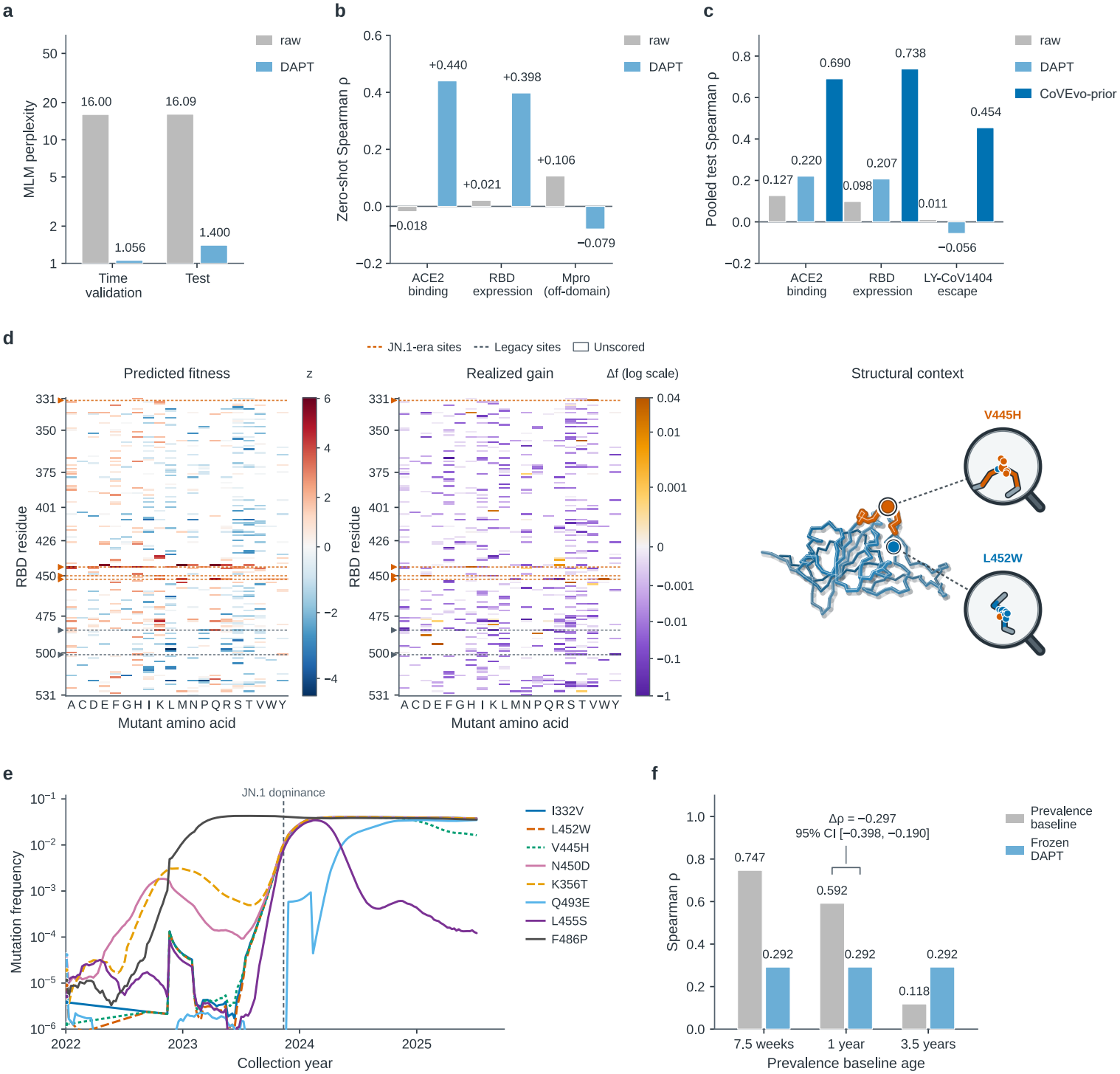
Model capabilities and links to observed evolution. **a**, Raw and DAPT perplexities by time window (record-level). Unique-haplotype values are in Table S2. Approximately 80% of temporal-validation and 74% of test records contain haplotypes seen earlier. **b**, Pre-SFT zero-shot evaluation on continuous ProteinGym labels, including the out-of-domain Mpro control. **c**, Three-model pooled Spearman correlations (raw ESM2, DAPT and CoVEvo-prior; Methods). **d**, Frozen predicted functional-score landscape and observed frequency-change matrix: predicted fitness in z units, realized gain in Δ *f* (log scale), and a structural panel mapping two of the displayed substitutions, V445H and L452W, onto the RBD. **e**, Eight retrospective examples selected by realized frequency gain; the dashed line marks JN.1 dominance on 12 November 2023. Zero frequencies are omitted from the log axis (lower limit 10^−6^). **f**, Prevalence references of different recency in the same outcome window; only the prevalence reference changes. The one-year paired difference and four-origin assessments are in Results and Table S4.

Before turning to stage 2, we asked whether the DAPT embeddings transfer outside the RBD assay family. We evaluated it before supervision (zero-shot, with no DMS label) on ProteinGym (Notin et al. 2023), a benchmark of continuous fitness labels across protein assays (Fig. 3b). Binding improved from −0.018 to 0.440 and expression from 0.021 to 0.398, whereas the out-of-domain main protease (Mpro) control (a non-RBD viral protease) changed from 0.106 to −0.079. Across the other 214 assays, mean correlation moved from 0.434 to 0.418 (Table S2). The gain is therefore concentrated in the RBD domain and appears before any DMS label is used; outside the domain, the mean change is small (−0.0155 across 214 assays). This is the strongest external evidence that adaptation learns RBD function rather than RBD vocabulary. Cross-antigen probes (H3N2, H5N1, RSV F, rabies G and Lassa GPC) (Welsh et al. 2024; Dadonaite et al. 2024; Simonich et al. 2026; Aditham et al. 2025; Carr et al. 2024) are reported in Fig. S4 and Table S9 and were not used for the primary claims.

Stage 2 adds SFT. To ask what supervision contributes beyond adaptation, we compared three models on the same pooled benchmark across all three backgrounds: raw ESM2, DAPT alone, and CoVEvo-prior, the prior-assisted variant that includes label-derived site priors and serves as the benchmark for this three-model comparison (Fig. 3c). Pooled binding correlations were 0.127, 0.220 and 0.690; expression values were 0.098, 0.207 and 0.738; escape changed from 0.011 to −0.056 and then 0.454. Both stages add ranking signal for binding and expression; for escape, DAPT is slightly below raw ESM2 (−0.056 vs 0.011) and the supervised stage supplies the gain (0.454). CoVEvo-prior carries label-derived priors and uses a different loss configuration, and the comparison pools across backgrounds, so this series is a component check. The CoVEvo within-target values are reported in the previous section (Fig. 1c). Together, the three comparisons show that adaptation supplies RBD-specific structure and supervision supplies assay-level ranking, with escape depending on supervision. Five-split stability of CoVEvo-prior is shown in Fig. S2b. Attribution matters because it makes the score diagnosable on a new background: a failure in domain structure points to adaptation, a failure in assay ranking to supervision.

### 2.5 CoVEvo predicts variant expansion from sequence

Assay accuracy and attribution are internal tests; the next question is whether the score tracks variation that actually spread. We froze the DAPT stage, scored the 552 RBD substitutions that had appeared by December 2022, and compared the scores with test-window frequency gain (Fig. 3d). The frozen DAPT-PLLR ranking was negatively associated with test-window gain (full-cohort *ρ* = −0.42; rare-cohort, *n* = 366, *ρ* = −0.174; Table S4), and the CoVEvo-prior composite was weak (rare-cohort *ρ* = 0.152). The landscape therefore compares functional score with realized change across observed variation.

The eight substitutions with the largest test-window gain were the JN.1-defining set (Wang et al. 2024; Liu et al. 2024) (F486P, I332V, K356T, L452W, L455S, N450D, Q493E and V445H; Fig. 3e), a single saltation event. The DAPT-PLLR ranking placed V445H last (552/552); only the CoVEvo-prior composite placed it in the top decile (7/552). The same panel maps V445H and L452W onto the RBD structure. The panel illustrates this boundary: a saltation is a haplotype-level event.

Prevalence and the score answer different questions (Maher et al. 2022; Obermeyer et al. 2022; Norwood et al. 2025). In the 2025-09-01–2026-09-01 outcome window, 53 of the 552 candidates reached at least 1% maximum GISAID frequency; of these, 30 were already at or above 1% one year earlier and 23 expanded from below it. The DAPT-PLLR ranking correlated with the outcome frequency at *ρ* = 0.292. Prevalence ranked the persistent 30; among the 23 expansions, the score’s top 10 contained 2 (4.8 times the 4.2% base rate, 23/552; *p* = 0.061). A prevalence snapshot from one year earlier (one-year-stale) correlated at *ρ* = 0.592 and outperformed the model (Δ*ρ* = −0.297, 95% confidence interval (CI) −0.398 to −0.190; paired block bootstrap). The score generates expansion candidates, while prevalence remains the persistence baseline; the two answer different questions.

Against the CoVFit future-genotype endpoint (Ito et al. 2025), the corrected-label pooled block-level ranking was positive (*ρ* = 0.318), but the 27 substitutions absent from the 2022 training data were null (*ρ* = 0.104; Methods).

### 2.6 CoVEvo’s embeddings connect to real-world immunity

Expansion tests one external consequence; antigenic relatedness tests another, independent of the DMS labels used for training. Functional assays measure what a substitution does to a protein; they do not measure how antigenically related two variants are, which is what surveillance needs. Serological maps supply that measurement: sera raised against one antigen are titrated against another, and the resulting pairwise titers are converted into antigenic distances (Smith et al. 2004), so poorly cross-neutralized pairs lie far apart. We refer to these titer-derived antigenic distances as serological features. These distances are independent of the DMS labels used for training, which makes them a test of CoVEvo’s embeddings themselves, and they are an external proxy for population immunity. CoVEvo’s embedding map organized 8,050 unique full-spike haplotypes, drawn from a 20,000-sequence sample (December 2019–July 2025), along a predominantly chronological direction. In a principal component analysis (PCA), the first principal component (PC1) accounted for 81% of variance and ordered early and late lineages, and the first two components accounted for 90% and separated the major variant clusters (Fig. 4a).

**Fig. 4.**
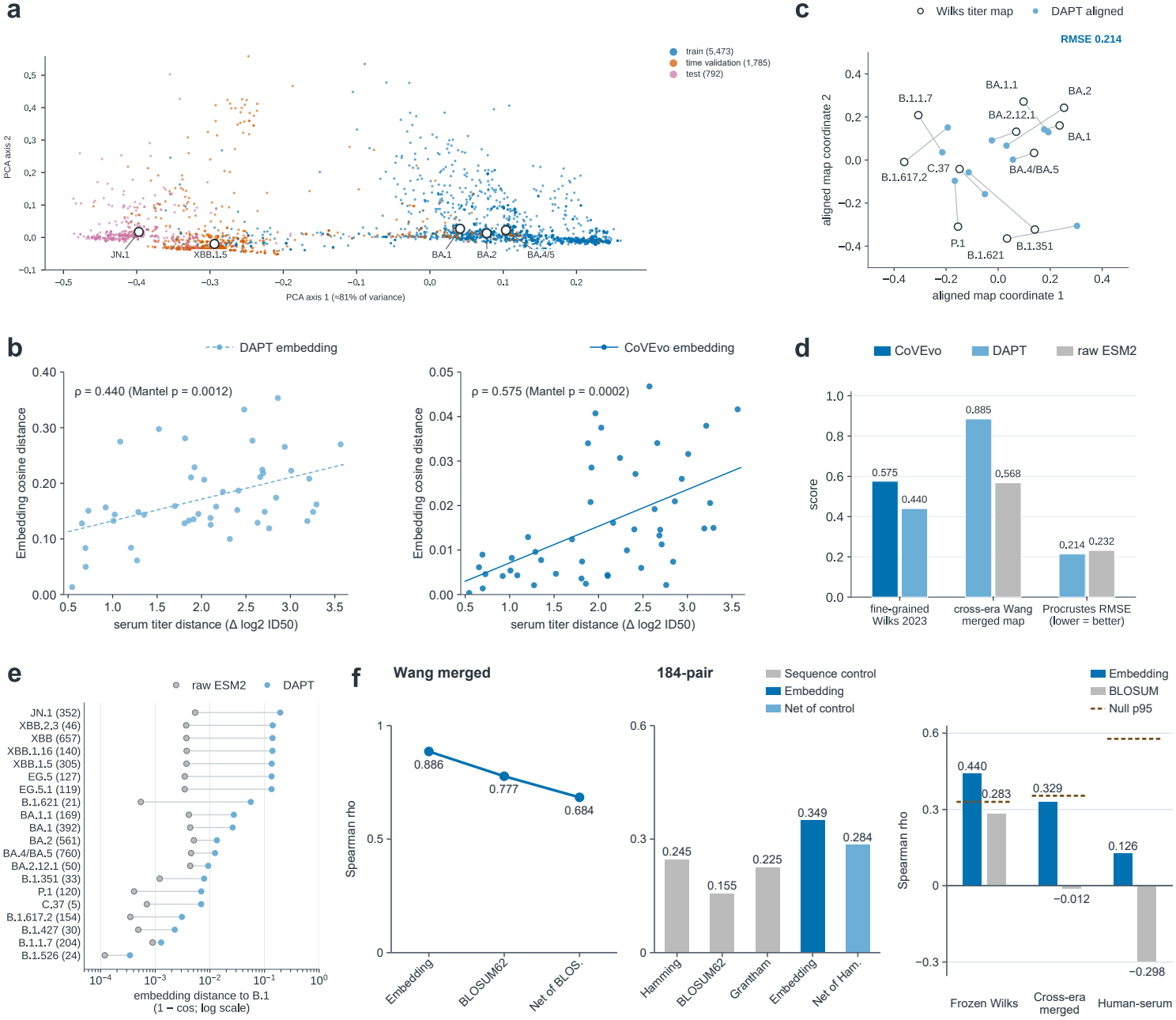
Sequence embeddings and independent serological measurements. **a**, PCA embedding map of 8,050 full-spike haplotypes: PC1 explains approximately 81% of variance and orders early and late lineages; PC1–PC2 explains approximately 90% and separates the major variant clusters. Panels b–f test this geometry against serological distances. **b**, Embedding–titer distance association for 11 Wilks antigens and 47 pairs (Mantel 1967), shown separately for DAPT (left) and CoVEvo (right) with independent y axes; Spearman *ρ* is given in each. The complete four-embedding comparison is in Fig. S3c. **c**, Procrustes alignment (Gower 1975), with RMSE 0.214 versus 0.232 for raw ESM2. **d**, Selected embedding comparisons for the fine-grained Wilks panel (Wilks et al. 2023) and the cross-era merged pair set (Wang et al. 2024). The complete four-embedding, three-pair-set comparison is in Fig. S3c. **e**, Distance from B.1 for 20 variants; the quoted ranges refer to the seven later-era variants. Raw and DAPT values are plotted per variant. **f**, Sequence-distance controls in the 184-pair subset and the 20-pair cross-era merged set, plus output-oriented null checks. The `Wang merged` label denotes this cross-era merged set reported by Wang et al. (2024).

We first asked whether CoVEvo’s embedding distances recover titer-derived distances across the Wilks panel (Wilks et al. 2023) (Fig. 4b). The panel contains 11 antigens and 47 evaluable pairs. For each pair, we computed the cosine distance between mean-pooled (residue-averaged) variant embeddings from layer 33 and compared it with the titer-derived antigenic distance using a Mantel permutation test (Mantel 1967). DAPT embedding distances correlated with titer-derived distances at 0.440 (Mantel *p* = 0.0012), and the post-SFT CoVEvo embeddings correlated at 0.575 (Mantel *p* = 0.0002). The two embeddings are plotted on independent axes because their cosine distances differ by about an order of magnitude. Procrustes alignment (Gower 1975), which fits the embedding map to the serological map by rotation and scaling, gave an RMSE (root-mean-square error) of 0.214, with MAE (mean absolute error) 0.195 and maximum error 0.368 (Fig. 4c), so the DAPT embeddings reproduce both the geometry and the rank order of the serological map. The embeddings therefore carry antigenic information that is geometrically consistent with the titer map; the complete four-embedding comparison is in Fig. S3c.

The Wilks panel is fine-grained and spans pre-Omicron to BA.5; the surveillance use case is antigenic change across eras. We therefore evaluated the same embeddings on the cross-era serum map (variants from different antigenic eras) of Wang et al. (2024), which contains a human-serum set (13 pairs) and a merged set (20 pairs) that overlap (Fig. 4d). On the merged set, DAPT distances correlated at 0.885, and on the human-serum set at 0.813 (Fig. S3c). DAPT also expanded the distance range from the early-pandemic B.1 variant for seven later-era variants, from 0.0035–0.0054 before adaptation to 0.1346–0.1943 after it (Fig. 4e). The DAPT embeddings are therefore strongest where the panel spans antigenic eras, and they give the dynamic range that makes era-level differences visible.

Two controls asked whether the association survives simple sequence difference and whether it supports a delivered output. Across the 370 reconstructible pairs (29 antigens), sequence-distance controls (Hamming 1950; Henikoff and Henikoff 1992; Grantham 1974) were Hamming 0.057, BLOSUM62 0.014 and Grantham 0.130. On the 184 pairs (20 antigens) where both embedding and titer distances exist, CoVEvo’s embedding correlation was 0.349 (recomputed 0.346) versus same-subset controls of Hamming 0.245, BLOSUM62 0.155 and Grantham 0.225; controlling for Hamming left a partial correlation of 0.284, and a two-way bootstrap (Efron 1979) over antigens and sera gave 0.073–0.685 (Fig. 4f). For the cross-era merged set, Wang et al. (2024) reported 0.886 for the embedding, 0.777 for BLOSUM62 and 0.684 after partialling out BLOSUM62 (Fig. 4f). The association therefore survives the sequence-distance control. A separate output-oriented evaluation used larger pair sets: 153 merged pairs and 55 human-serum pairs, distinct from the 13/20-pair embedding analysis.

The proposed displacement score correlated at 0.329 on the merged set, below the random-grouping 95th percentile (a null reference) of 0.354, and at 0.126 on the human-serum set, below the 0.578 null quantile. On the Wilks panel, the frozen estimate of 0.440 exceeded its 0.33 null quantile, but its paired advantage over BLOSUM was not established. The output criteria were therefore not met overall, and no antigenic-displacement score was delivered (Table S5); serology supports the antigenic meaningfulness of the embeddings and serves as its independent check.

### 2.7 Reporting layer makes surveillance briefs traceable

A traceable report is what allows the score to support a decision, so the remaining test is the delivery layer. The reporting layer turns a scored record into a brief in which 99.8% of numbers are tied to the artifact that produced them (Fig. 5a). One LLM agent plans the analysis, calls deterministic tools (Yao et al. 2023; Schick et al. 2023), writes the brief, and records every numerical claim in a ledger (Gao et al. 2023; Rashkin et al. 2023); an audit guardrail then checks each claim against its source. Because the layer can only report what reaches it, records lost at quality control (QC) cannot be scored or reported, and silent loss would make later coverage statements unverifiable (Brito et al. 2022). We therefore first quantified ingestion retention on four retrospective GISAID RBD-sequence batches, each a 1,500-record slice from one half-year window (2021 H2, 2022 H1, 2022 H2 and 2023 H1). Every discarded record was logged with its reason rather than dropped; retention ranged from 62% to 92% (per-batch counts in Supplementary Methods S8). Counting loss explicitly is the first capability of the layer.

**Fig. 5.**
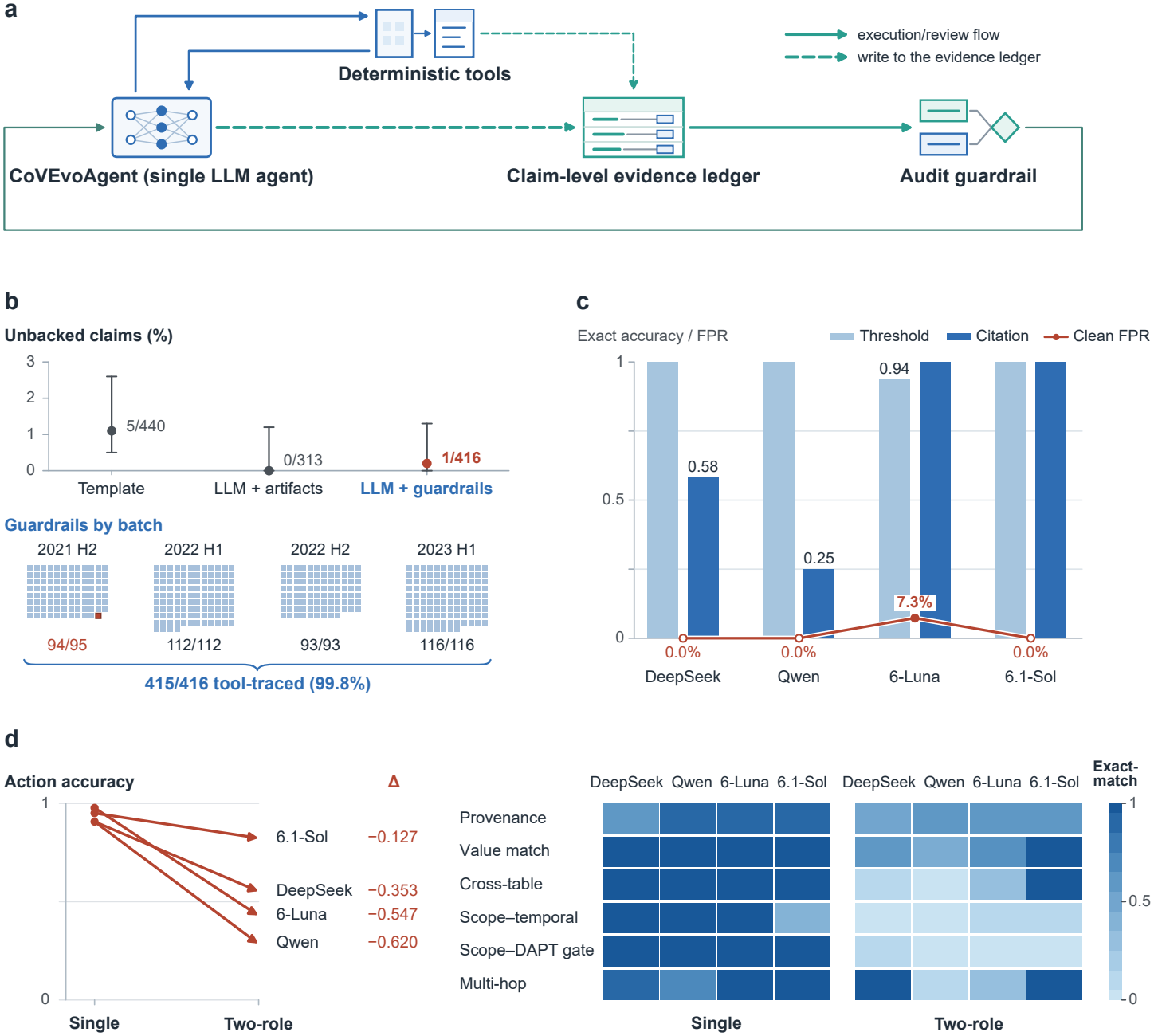
CoVEvoAgent’s traceable single-agent reporting workflow. **a**, A single LLM agent plans the analysis, queries deterministic tools, writes the brief and records each claim in a claim-level evidence ledger; an audit guardrail checks claim-to-artifact links and can request revision or abstention. Solid arrows denote execution and review flow; dashed arrows denote writes to the evidence ledger. **b**, Primary reporting comparison across four real GISAID batches (12 briefs). Bars show unbacked numerical claims: 1.1% for the deterministic template (5/440), 0% for the LLM with artifacts in context (0/313) and 0.2% for the LLM with tool guardrails (1/416). Per-batch grids give the share of tool-traced claims: 94/95, 112/112, 93/93 and 116/116 (415/416 = 99.8%). Required abstentions were stated in 12/12 guarded and context-only briefs versus 0/4 template briefs. **c**, Real-error audit (100 cards, 36 defect and 64 clean). Bars show exact detection of unsupported thresholds (96 card-by-repeat tests) and fabricated internal citations (12 citation card-by-repeat tests); the line shows clean false-positive rates. Threshold detection was near-complete for all models; citation detection ranged from 0.25 to 1.00, and ChatGPT-6 Luna alone flagged 7.3% of clean cards. **d**, Multi-source boundary (100 cards). The line plot shows single-agent and two-role action accuracy; heat maps give exact-match accuracy by question type. Adding an auditor reduced accuracy for every model. Panels b–d use three repeated runs at temperature 0.0. The figure labels DeepSeek and Qwen denote DeepSeek-V4.1-Flash and Qwen3.8-27B; 6-Luna and 6.1-Sol denote ChatGPT-6 Luna and ChatGPT-6.1 Sol.

The layer’s tested alarm budget and availability boundary are reported in Supplementary Methods S8. We then asked whether CoVEvo-prior changes a triage decision in a real replay. The retrospective triage reduced a 40-candidate concurrent set (candidates co-circulating in the same window) to 12 (70%); separately, 37 of 38 lineage-set substitutions were scoreable and 27 passed the plausibility gate (DAPT-PLLR decile ≥0.95); the risk gate required risk_z ≥0.75 and the escape gate z_escape ≥1.5. CoVEvo-prior and prevalence-only rules both alerted on 9 October 2023 under the first-week-at-0.1% definition, giving zero additional lead time, and the 0.05% and 0.1% settings captured all four replay targets before the reference milestone, whereas 0.5% and 1% did not. The deliverable is therefore a smaller, traceable review set with known coverage. The replay establishes candidate reduction and timing under a specified filter; false-positive reduction and review time are outside its endpoints.

Having characterized the layer’s inputs and operating envelope, we evaluated it on its own terms, because a correct number can still be reported without support. The deployed workflow separated computation from report composition (Fig. 5a): the agent queried deterministic tools and wrote the brief; each claim, meaning a numerical statement in the brief, was recorded in a claim-level ledger that stores the source file and JavaScript Object Notation (JSON) field behind it, and checked against its artifact by an audit guardrail. The guardrail operated after generation and did not rewrite the report; it could request revision or abstention. The capability is inspectability of the reporting process: 415/416 numerical claims can be traced to the tool call that produced them. We test this workflow in the four-batch comparison below.

To test the layer, we built two audit sets from the same four batches. The real-error set contains 100 cards, each a rendered brief plus its ledger labelled defect or clean: 36 carry a real defect (32 unsupported thresholds and 4 fabricated internal citations) and 64 are clean. The multi-source set contains 100 cards covering provenance, value matching, cross-table combination, multi-hop actions and scope. We tested four LLMs with three repeated runs per card at temperature 0.0: DeepSeek-V4.1-Flash, Qwen3.8-27B, ChatGPT-6 Luna and ChatGPT-6.1 Sol; prompts and card construction are in Supplementary Methods. The two sets test different capabilities: defect detection in the first, action selection under conflicting evidence in the second.

Across the four batches, the guarded condition produced 416 numerical claims in 12 briefs, of which 415 (99.8%) were traced to a tool call recording a source file and JSON field (Fig. 5b). One claim was an unbacked (no supporting artifact) fabricated citation (a self-citation to “report §5.4”); per-batch traceability was 99.0% in the 2021 H2 batch and 100% in the other three. The deterministic template produced 5 unbacked claims out of 440 (1.1%), and the context-only LLM (artifacts in the prompt, no tools) produced 0 out of 313 but no tool-level trace, so its claims cannot be traced to a tool call. Both LLM conditions stated required abstentions in 12 of 12 briefs, versus 0 of 4 template briefs (Table S7). The layer therefore delivers claim-level provenance at 99.8% and explicit abstention (Geifman and El-Yaniv 2017; Kamath et al. 2020) in every brief; the one exception is a fabricated citation, which the audit flags.

On the real-error set, unsupported thresholds were detected almost completely: 1.00 for DeepSeek-V4.1-Flash, Qwen3.8-27B and ChatGPT-6.1 Sol, and 0.94 for ChatGPT-6 Luna across 96 threshold card-by-repeat tests (32 threshold cards × 3 repeats). Fabricated citations were model-dependent: 0.58 for DeepSeek-V4.1-Flash, 0.25 for Qwen3.8-27B, and 1.00 for ChatGPT-6 Luna and ChatGPT-6.1 Sol. Clean false-positive rates (FPR) were 0 for three models and 7.3% for ChatGPT-6 Luna (Table S8). Threshold defects were therefore detectable by all four models, whereas fabricated citations separated them; that difference marks where the audit’s current leverage ends.

On the multi-source set, adding an auditor reduced action accuracy for every model (Fig. 5d). The loss concentrated in one transition: when the reference action was reject, a correct analyst rejection was flipped to accept in 108/111 (DeepSeek-V4.1-Flash), 179/193 (Qwen3.8-27B), 142/164 (ChatGPT-6 Luna) and 35/38 (ChatGPT-6.1 Sol) of the broken cases; Qwen and Luna additionally upgraded 14 and 18 correct qualify actions to accept. False rejection of a correct accept was 1/0/0/0. The auditor role introduced an acceptance bias.

Together, the reporting results separate three properties (numerical support, evidence provenance and action reliability) and make each inspectable. Traceability turns the score into a reviewable decision aid: 99.8% of numbers in the brief can be traced, and the layer abstains when support is missing.

To make the frozen model and the reporting layer usable without local installation, we deployed the CoVEvoAgent web application at https://covevoagent.zjuaim.com/. A user can submit a spike sequence or a batch of up to 30 sequences and receive three channels of evidence (functional effect, naturalness and observed frequency) side by side; batch submissions can be rendered as a traceable report in either a deterministic-template or a live-LLM mode. Single-sequence scoring is available without an account, the score view keeps the three channels and their labels visible, and the report view returns the brief together with its claim-level ledger and audit, so a user can move from a sequence to a source-linked review without local model installation or manual table assembly.

## 3 Discussion

CoVEvoAgent brings together functional interpretation, external evaluation and traceable reporting in a single surveillance-oriented workflow. The strongest functional evidence concerns binding and expression. The pre-SFT ProteinGym comparison (Notin et al. 2023) shows that adaptation contributes RBD-specific signal, and the serological analyses (Wilks et al. 2023; Wang et al. 2024) identify measurable relationships between sequence embeddings and experimental distances. The reporting experiments (Gao et al. 2023; Rashkin et al. 2023) add a different capability: numerical claims and omissions can be examined through their sources. These contributions are complementary.

The system’s contribution is the connection between a domain-specific assessment model and an inspectable reporting process. Functional outputs remain tied to assay and background definitions; external measurements provide context without changing those definitions; reporting records expose coverage, numerical support and abstention. CVRW and ViroBioTree make evidence traceable to literature sentences and annotation nodes, respectively (Yang et al. 2026a; Lai et al. 2026); CoVEvoAgent’s unit is narrower, requiring each numerical statement in a brief to resolve to the tool call, source file and JSON field that produced it. This design allows a report to retain useful functional information even when a population-level forecast or antigenic-displacement output is unsupported, and makes each result’s source and limitations reviewable; it does not make the underlying biological evidence correct.

The distinction between CoVEvo’s functional scores and population expansion is important for interpretation. Experimental RBD landscapes and population association analyses measure different processes (Starr et al. 2022; Obermeyer et al. 2022). A substitution-level functional score is not a complete description of the circulating haplotype or its epidemiological context. Lineage-level systems such as CoVerage nominate variants from frequency and antigenic scores (Norwood et al. 2025), but they do not measure RBD assay-level phenotypes or audit artifact-level numerical provenance; the present system addresses those two objects. The division is by endpoint: TEMPO reports site-level mutation probabilities without functional effects (Zhou et al. 2023), PRIME reports binding and expression under the position-holdout protocol, and DeepCoV reports lineage dominance over a one-month horizon (Gibson et al. 2026; Yang et al. 2026b). In the tested comparisons, prevalence and recent growth supplied stronger population-level rankings, including when the prevalence reference was one year old. These findings limit the evaluated CoVEvo model and endpoints. The retrospective trajectory examples are valuable for inspection because their selection and temporal meaning remain explicit.

Serology provides a further distinction between informative embeddings and validated outputs. The DAPT embeddings were strongest on the cross-era map (Wang et al. 2024) (Fig. S3c). They had a wider distance range, which is a resolution property. The matched sequence-distance control (Hamming 1950; Henikoff and Henikoff 1992; Grantham 1974) supported an additional association, whereas the output-oriented null comparisons did not support delivery of a displacement score.

Evaluation provenance also changes the interpretation of apparent model gains. The prior-assisted runs used label-derived site priors and are diagnostic; the primary no-prior results remain development estimates because the test split and checkpoint selection informed development (Methods). On the held-out position fold, binding was essentially unchanged (0.666 to 0.660) and escape higher (0.165 to 0.268), whereas expression fell (0.671 to 0.542); transfer to unseen positions is axis-dependent.

For surveillance operations, candidate reduction and transparent reporting may be useful without earlier alerting. The replay measured candidate counts, coverage and timing under a specified filter and produced no additional lead time; whether the reduced set changes triage safety, expert workload or downstream outcomes was not measured. The reporting results demonstrated traceability and explicit abstention. In the real-error audit, unsupported thresholds were detected almost completely, but fabricated internal citations remained model-dependent (7/12 for DeepSeek-V4.1-Flash and 3/12 for Qwen3.8-27B), and ChatGPT-6 Luna flagged 7.3% of clean cards. In the multi-source stress test, adding an auditor role reduced action accuracy for every model, most sharply for Qwen3.8-27B (0.907 to 0.287). Tool traces establish provenance. The audit tasks are stress tests with policy-derived labels and no human gold. Operationally, VibReport converts routine Pathogenwatch cholera analyses into four audience-specific report cards and assesses genomes against the Global Task Force on Cholera Control definition of epidemic cholera (Naughton et al. 2026). It addresses report content and case-definition checks, not sequence-based prediction or artifact-level numerical auditing.

Several limitations remain. The audit stress tests are small: 100 cards each, from four batches or four reports. The real-error audit contains two real error types at a fixed claim position, and the multi-source audit relies on policy-derived labels. The supervised component concentrates on one protein region and limited experimental backgrounds, and complete feature manifests, per-target uncertainty estimates and calibration identities are required for reproducibility.

CoVEvoAgent integrates RBD functional assessment, external serological and evolutionary context, and source-linked surveillance reporting. Domain adaptation and supervision supply measurable functional signal; independent controls distinguish that signal from population-spread forecasting and calibrated antigenic-displacement prediction; and the reporting layer makes numerical support, coverage and abstention inspectable. The supported use is evidence-informed review of observed variation with explicit scope and provenance. Extending the same claim-level discipline to additional antigens and to prospectively accrued sequence batches is the next step.

## 4 Methods

CoVEvoAgent’s three components introduced above are implemented as follows. It did not generate viral sequences or create new experimental measurements. Operational detail and per-run settings are provided in Online Resource 1, Supplementary Methods; prompt templates, decoding parameters and card manifests are retained in the released audit artifact; dataset, model and reporting distinctions are summarized in Tables S1–S12.

### 4.1 Sequence resources and quality control

The development resource comprised 17,439,965 spike protein sequences from GISAID (Global Initiative on Sharing All Influenza Data) (Khare et al. 2021; Shu and McCauley 2017) and 18,495,667 metadata records from the 2019 novel coronavirus resource (RCoV19) (Song et al. 2020; Zhao et al. 2020), spanning December 2019 to July 2025. Sequences and metadata were joined on the GISAID accession (EPI_ISL). After duplicate removal and the date, host, length and ambiguity filters, 13,856,876 records remained (Table S1). These were routed to the three windows; the adaptation window was balanced-sampled to 1,000,000 accessions before extraction. RBD sequences were defined by spike positions 319–541 (Wu et al. 2020); extraction used direct coordinate slicing when the query was sufficiently similar to the reference (identity ≥0.6) and pairwise alignment to the Wuhan-Hu-1 reference otherwise (400,255 slices and 2,261,795 alignments before the prefix audit). RBD extraction, a second QC pass and a 56-record prefix audit left 968,154 adaptation, 1,171,305 temporal-validation and 522,535 test records (2,661,994 in total). Identifier-level separation did not prevent haplotype recurrence, so perplexity was evaluated by record and by unique haplotype. Sequences were deduplicated on EPI_ISL before joining; the 17,366,274 records that matched metadata are the denominator for all downstream counts, and the 2,661,994 windowed RBD records are the denominator for all sequence analyses. Records were selected by balanced sampling but not reweighted or imputed. Cohort composition is summarized in Table S1.

Perplexity (PPL) was computed as

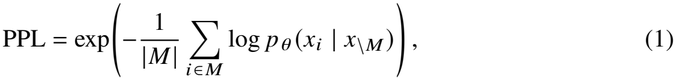

where *M* is the set of masked positions and *x*_\_*_M_* the unmasked context.

To evaluate the frozen model after the development cutoff, we obtained the GISAID export of 13 September 2026 (hereafter the 2026-09 export; downloaded 13–14 September 2026): 416,178 genome records in 45 date chunks spanning collection dates 1 September 2024–1 September 2026. The evaluation window after 9 July 2025 contained 131,381 usable RBD sequences and was used only for evaluation. Nextclade 3.23.0 supplied alignment and translation (Aksamentov et al. 2021). Corrected indexing retained alignment-column to reference-position correspondence; the corrected inventory of the 2026-09 export contained 554 substitutions.

### 4.2 Sequence-only two-stage model (CoVEvo) and primary functional protocol

CoVEvo used ESM2-650M (Lin et al. 2023) with a frozen backbone and LoRA (Hu et al. 2022) for masked-language-model domain adaptation (Fig. 1b).

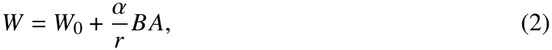

where *W*_0_ is the frozen pretrained weight, *B* and *A* are the trainable low-rank factors, *r* = 8 is the rank and *α* = 16 the scaling parameter. Adaptation used rank 8, scaling 16 and LoRA dropout 0.05 on the query, key, value and dense projections, with the language-model head frozen and 15% of RBD tokens masked; masked tokens followed the standard 80/10/10 replacement scheme. The recorded run used four H100 80 GB devices, a per-device batch of 32, no accumulation (effective batch 128), bfloat16 (bf16) precision, gradient checkpointing and DeepSpeed Zero Redundancy Optimizer (ZeRO)-2 (Rajbhandari et al. 2020). Optimization used AdamW with learning rate 2×10^−4^ and an effective batch of 128 (four processes with a per-device batch of 32, no accumulation); the training schedule, early-stopping details and trainable-parameter share are in Online Resource 1, S3. ESM2-650M is a widely used scale for zero-shot and DMS benchmarks and is proportionate to the 29,051-label supervised corpus, whereas larger variants carry higher overfitting risk at this density. LoRA preserves the pretrained naturalness signal that supports zero-shot transfer while adapting a highly redundant RBD corpus, and yields a small released artifact that can be paired with different task heads. Supervised assessment used 29,051 mutation–assay labels for ACE2 receptor binding, RBD protein expression and single-antibody (LY-CoV1404) escape on the BA.1, BA.2 and Wuhan-Hu-1 backgrounds (Starr et al. 2020, 2022). A shared encoder processed wild-type and mutant sequences and combined global, mutation-site and local embeddings, their differences, external features and assay/background context; the standard assessment used the regression head. CoVEvo-prior included label-derived site summaries; an audit identified contributions from held-out-position labels, so the primary analysis excludes those priors. CoVEvo was retrained with the three label-derived site columns fixed at zero, without changing the input dimension. CoVEvo-prior results are retained as diagnostic evidence. The two variants also differ in loss configuration: CoVEvo-prior uses the original loss (Huber 1.0, ranking 0.1), whereas CoVEvo uses the later loss (Huber 0.5, ranking 1.0, with the ranking term applied to the regression output). The source datasets, exclusions and per-assay composition of the labels are given in Online Resource 1, Supplementary Methods S2.

The primary CoVEvo model uses the checkpoint-1300 adapter and head bundle on a frozen ESM2-650M backbone; its exact identifier and adapter/head checksums are recorded in the Zenodo deposit manifest, and its backbone revision, feature manifest and training configuration are documented in the repository. The 29,051 labels were divided by position into 23,337 training, 2,998 validation and 2,716 test labels; removing 51 ACE2-binding training labels above 5.0 (0.55% of 9,290 binding training labels; retained range 0.0001–4.92) to keep the Huber loss from being dominated by the extreme upper tail left 23,286 training labels. Evaluation used the 2,716 test labels: 323 per binding and expression cell, and 239, 256 and 283 escape labels for BA.1, BA.2 and Wuhan-Hu-1. The 2,998 validation labels were used for checkpoint selection.

Supervised fine-tuning kept the ESM2 backbone frozen and trained the loaded LoRA adapter together with the task heads. Each substitution was represented by encoder-derived global, mutation-site and local channels, concatenated with external features, missingness masks and assay and target embeddings into a 10,300-dimensional vector (channel definitions in Online Resource 1, S3). Each assay had a shared 512-unit Gaussian error linear unit (GELU) layer with dropout 0.1 and three 1-dimensional outputs for regression, classification and ranking. The loss combined Huber regression (weight 0.5), focal binary cross-entropy for the top-decile label (weight 0.2, *γ* = 2.0) and a pairwise margin-ranking term on the regression output (weight 1.0, margin 0.1). Training used 10 epochs, AdamW with learning rate 1 × 10^−4^, effective batch 64 (16 per device × 4 accumulation steps on one H100), maximum length 225 and early stopping on validation Spearman correlation (patience 5); the training seed was 42.

### 4.3 Functional splits, summary metrics and evaluation checks

The development partition contained 164 training, 20 validation and 17 test positions. Positions were assigned to splits, so every substitution at a given position belonged to exactly one partition; this makes the evaluation a position-holdout test. The position-to-partition assignment was generated once and held fixed for every reported model; the 51 ACE2-binding outliers above 5.0 were removed only from the training split, leaving validation and test labels unchanged. Earlier development compared checkpoints on the test split; the released checkpoint-1300 model was selected on validation Spearman and scored once on test, so the reported test values are development estimates. A subsequent assessment excluded the 87 positions that had appeared in any development-era test split, retrained the primary model on the lockbox training positions with validation-based early stopping (best checkpoint 900) and scored the held-out test positions once (Table S12).

The primary metric was Spearman correlation within an assay–background target, macro-averaged over the three backgrounds.

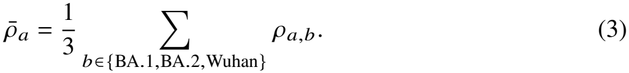

Pooled correlations were used for the three-model comparison (Fig. 3c) and for the output-format alignment (Fig. 2b); primary results used within-target correlations throughout. A 22-condition antibody panel, two historical functional evaluations and split-conformal coverage summaries supplied separate checks (Greaney et al. 2021a,b; Starr et al. 2021a,b; Dong et al. 2021) (Fig. 1d–f; Table S3). The conformal summary reports a nominal 90% level; group coverage is empirical and varies under distribution shift (Angelopoulos and Bates 2023; Gibbs and Candès 2021; Lei et al. 2018). Coverage was computed for the released checkpoint, with the validation split used for calibration and the test split for evaluation at *α* = 0.10 (nine assay–target groups).

Zero-shot evaluation used raw ESM2 and pre-SFT DAPT scores against continuous ProteinGym labels (Notin et al. 2023; Meier et al. 2021); the broader comparison covered 217 assays and 696,311 single substitutions.

Development-stage comparisons included EVEscape, MLAEP and E2VD (Thadani et al. 2023; Han et al. 2023; Nie et al. 2025). Within-target results, pooled regression and classification AUC were separated into the corresponding panels (Fig. 2a–b); missing background-specific results were left unfilled. The 2×2 alignment retrained E2VD under our regression and classification formats on the same split, so the comparison is matched at the output level. CoVEvo was evaluated on the same split under the same regression and classification formats. The backbone control compared the comparator’s embedding with ESM2 on its own folds (Fig. 2c), and additional prior-assisted benchmark runs are reported in Table S10. Dispersion terms and home-benchmark controls are in Table S6.

### 4.4 Functional landscapes and temporal frequency comparisons

The landscape analysis juxtaposed the frozen functional-score matrix with observed changes in maximum frequency between windows (Fig. 3d); the matrices have different units and are shown as separate measurements. Eight trajectory examples were selected retrospectively by observed frequency gain (Fig. 3e); their selection makes them illustrative.

Historical mutation-level analyses used origins in June 2021, December 2021, June 2022 and December 2022. The December 2022 inventory contained 552 substitutions, including 366 with a maximum frequency below 1% at the origin (the rare cohort). Comparators included the least-squares slope of weekly frequency over the eight weeks before the origin and prevalence references; in the baseline-recency analysis the candidate set, scores and outcome window were fixed while the prevalence date varied (Fig. 3f). Mutation-level assessments across the four origins are in Table S4.

The CoVFit future-genotype endpoint was a retrospective block-level Spearman correlation between the frozen DAPT-PLLR score and the frequency of substitutions in the 2025-07-10–2026-09-01 window, with mutations grouped into co-occurrence blocks (*φ* ≥ 0.9); the decisive stratum was substitutions absent from the 2022 training data. After the corrected-label rebuild, the endpoint contained 121 substitutions in 94 blocks and the novel stratum contained 27 substitutions in 20 blocks.

### 4.5 Serological validation and embedding controls

The map displayed embeddings of 8,050 unique full-spike haplotypes (Fig. 4a). The Wilks resource (Wilks et al. 2023) contributed 11 antigens and 47 evaluable pairs; the separate cross-era resource is the human and hamster serum map of Wang et al. (2024), whose human-serum and merged versions overlap.

Embedding distances were cosine distances and were compared with titer-derived distances (Smith et al. 2004) using Spearman correlation and Mantel testing (Mantel 1967), with *p*-values obtained by permuting the labels of one distance matrix. Procrustes alignment centered both maps, scaled each to unit Frobenius norm and fitted a rotation (Gower 1975), whereas PCA displayed geometry; all four definitions are in Online Resource 1, S6. The alignment analysis used 200 resampling iterations over antigens (Efron 1979); the 184-pair control used a separate two-way bootstrap over antigens and sera (Reproducibility and statistical analysis). Raw ESM2, DAPT and SFT embeddings were compared within each dataset; dynamic range was reported descriptively. A separate control used 184 matched pairs and Hamming, BLOSUM62 and Grantham distances (Hamming 1950; Henikoff and Henikoff 1992; Grantham 1974), with a partial correlation controlling for Hamming (Online Resource 1, S6). An output-oriented evaluation used frozen pair sets with random-grouping nulls. The candidate score was the Spearman correlation between embedding and titer distances; the delivery criteria were that the observed correlation exceed the random-grouping 95th percentile and that the paired embedding-minus-BLOSUM difference have a 95% bootstrap interval excluding zero. Failure of these criteria prevented delivery of an antigenic-displacement score.

### 4.6 Surveillance operations

The operational layer was evaluated separately. Alarm calibration summarized rising-unit counts over 315 weekly cutoffs; the threshold frequencies are reported with the operational results. Three software checks used a control week and two injection scenarios and tested triggering behaviour. The deployment replay applied a functional-plausibility filter to concurrent alert candidates. Coverage, passage and reduction were defined as

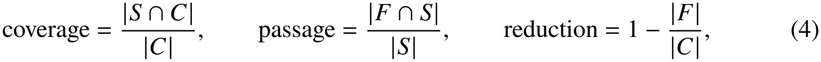

where *C* is the concurrent candidate set, *S* the scoreable subset of *C* and *F* the subset passing the plausibility filter. Added lead time was defined as

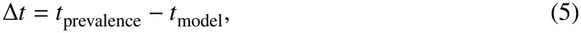

relative to the prevalence-only rule at the same first-week-at-0.1% threshold. The filtering comparison used the 40 candidates that crossed the threshold before the reference milestone. In the deployment replay, risk_z is the mean of the ACE2-binding, RBD-expression and LY-CoV1404-escape z-scores; z_escape is the LY-CoV1404-escape z-score; the DAPT-PLLR decile is the within-pool percentile. Thresholds: risk_z ≥ 0.75, z_escape ≥ 1.5, DAPT-PLLR decile ≥ 0.95. Rising means first-week frequency ≥ 0.1%. The four replay targets are I332V, L452W, V445H and N450D; the reference milestone is JN.1 dominance on 2023-11-12.

### 4.7 Reporting system and audit stress tests

The deployed system used one LLM agent that planned the analysis, queried deterministic tools, analysed returned artifacts and wrote the brief (Schick et al. 2023; Yao et al. 2023). Tools exposed existing numerical outputs, frequency records, ingestion-quality reports and serology tables; they did not generate new biological measurements. Each claim was written to a claim-level evidence ledger; an audit guardrail checked it against the referenced artifact and could request revision or abstention (Geifman and El-Yaniv 2017; Kamath et al. 2020), without rewriting the report.

Four models were used: DeepSeek-V4.1-Flash, Qwen3.8-27B, ChatGPT-6 Luna and ChatGPT-6.1 Sol. All conditions ran at temperature 0.0 without a sampling seed; the mode comparison repeated each LLM condition three times per batch, and the audits repeated each card three times. Endpoints, serving configuration and the limits of snapshot identification are given in Online Resource 1, Supplementary Methods S9.

Reporting modes were compared over four batches: a deterministic template, an LLM with artifacts in context and an LLM with eight guarded tools. Each LLM condition was repeated three times per batch. Numerical claims were regular-expression matches after masking mutation names, lineages and dates, so a claim is a matched token. Tool-level provenance was the share of a brief’s claims attributable to a tool call recording source file and JSON field. The unsupported-claim rate was

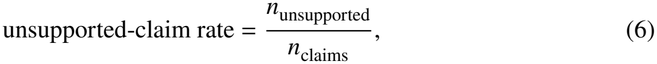

with *n*_claims_ the number of numerical claims extracted from that brief and *n*_unsupported_ those lacking a supporting numerical artifact. Interval estimates for proportions used the Wilson score interval (Wilson 1927),

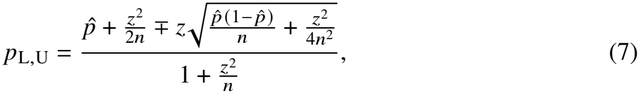

reported at *z* = 1.96. Claims were nested within briefs and batches; the intervals describe claim-level proportions; the brief-level comparison is primary.

Each card was run three times at temperature 0.0; one card×repeat is a card-by-repeat test. The real-error audit drew 100 cards (36 defect, 64 clean) from the four batches and three modes; a card was correct only when the returned defect set exactly matched the reference set.

The multi-source test used 100 cards covering provenance, value matching, cross-table combination, multi-hop actions and scope; policy labels were the reference. The two-role condition added an auditor that could return a defect or accept the analyst’s action. Card construction, prompts and model settings are in Supplementary Methods.

### Figure preparation

Figures were generated with Python 3 (matplotlib) and exported as vector graphics; the delivered vector sources were used for the final assembly.

### 4.8 Web application

The CoVEvoAgent web application is a five-page FastAPI site with a JavaScript scoring console; English and Chinese pages share the same API and layout. The score page aligns the submitted spike sequence to the reference, extracts RBD substitutions under the deployed alignment convention, and runs the frozen CoVEvo or CoVEvo-prior head (bf16 on GPU; fp32 on the CPU fallback used by the public instance). It returns raw and DAPT PLLR and the three assay z-scores, an equal-weight triage composite, and observed-window/legacy-backlog membership; per-substitution frequency values are withheld from the public build under GISAID terms. The report page calls the same deterministic tools as the reporting layer; the live mode uses DeepSeek-V4.1-Flash with a guarded tool loop, at most eight tool-calling turns and temperature 0. Single-sequence scoring, batch upload and live report generation are available without an access token; the DeepSeek key is held server-side and never sent to the browser. Uploaded batches are held in a local working directory for scoring; the service keeps no user account or sequence database. Validation against a published batch reproduced 23/23 substitutions, with a raw PLLR maximum |Δ| of 0.0005 and exact z-score reproduction; the QC paths for deletion, gapped paste, ambiguity and out-of-window substitution also passed.

### 4.9 Reproducibility and statistical analysis

All model training used a fixed seed of 42, and DAPT and SFT were each run once; reported performance is therefore a point estimate from a single training trajectory. The LLM audits used three repeated runs per card because the audit APIs exposed no sampling seed; these repeats characterize deployment variability. Evaluation of a frozen checkpoint on a fixed split is deterministic.

Confidence intervals use the resampling unit stated in each table note. Temporal comparisons use a paired block bootstrap over 528 candidate-carrying clusters nested in 698 frozen *ϕ* ≥ 0.9 blocks with 2,000 draws; the block is the resampling unit because mutations within a block are not independent. Serology uses 200 bootstrap draws over pairs, the alignment analysis uses 200 resampling iterations over antigens, and the two-way bootstrap for the 184-pair control uses 1,000 draws over antigens and sera. Correlation differences are defined as Δ*ρ* = model−comparator and reported as paired block-bootstrap means. Proportions use Wilson score intervals at *z* = 1.96. Where a source artifact reported only a standard deviation, it is reported as such.

Cross-antigen rows were corrected with Benjamini–Hochberg at the virus level; correction was applied within each table family, and each table note states that family. Cross-antigen probes are reported in Supplementary Methods S10, Fig. S4 and Table S9. Missing background-specific values were left missing. Hyperparameters were fixed before evaluation: LoRA rank 8, scaling 16, 15% masking, learning rates, batch sizes, loss weights and early-stopping criteria. The later position fold was defined after the development-stage evaluation.

DAPT used four H100 80 GB graphics processing units (GPUs) with DeepSpeed Zero Redundancy Optimizer (ZeRO)-2; downstream scoring and audits did not require multi-GPU training. Software versions and run commands are recorded with the released artifacts; checkpoint hashes and internal artifact identifiers are recorded in the Zenodo deposit manifest and repository.

## Statements and Declarations

### Ethics approval

Not applicable.

### Consent

Not applicable.

### Data availability

Sequences were obtained from GISAID and the accompanying metadata from RCoV19 (Song et al. 2020; Zhao et al. 2020); GISAID sequence access is subject to its terms and contributor acknowledgements. Published DMS and Wilks serology datasets are described in the cited studies (Starr et al. 2020, 2022; Wilks et al. 2023). Antibody structures are publicly available from the RCSB Protein Data Bank; accession codes are listed in Supplementary Methods S4.

The CoVEvoAgent web application is available at https://covevoagent.zjuaim.com/, and the training and evaluation code, the minimal surveillance loop and the reporting layer are available on GitHub at https://github.com/zjupgx/CoVEvoAgent. Released LoRA adapters, task heads and the five largest redistributable prepared data splits are deposited at Zenodo (DOI 10.5281/zenodo.24934326), with a manifest and SHA-256 checksums. The released model artifacts are LoRA adapters and task heads over ESM2-650M; the backbone is not redistributed and is obtained from its upstream source. Checkpoint, feature-manifest and training metadata are documented in the deposit and repository. GISAID sequence data remain governed by the Database Access Agreement and are not redistributed, nor are per-sequence tables derived from them.

## Funding

This work was supported by the Zhejiang Provincial Natural Science Foundation of China (LDT23H1901), the National Natural Science Foundation of China (92369107), the International Cooperation and Exchange Programs of the National Natural Science Foundation of China (W2412017, 2024VTJP1003), and the Fundamental Research Funds for the Central Universities (226-2026-00022).

### Authors’ contributions

Z.Z. and Q.H. conceived the study, supervised the project and provided overall guidance on research design and interpretation. X.X. designed the research framework, carried out the major methodological development and implementation. Y.W., Y.S., S.Y., Y.C. and X.Z. contributed to data collection and curation, model evaluation. W.Z., B.Z., J.C. and Y.L. provided research resources and advice on model evaluation. X.X., Y.W., Y.S. and Z.Z. drafted the manuscript. All authors read and approved the final manuscript.

## Acknowledgements

We thank the Information Technology Center and State Key Lab of CAD&CG, the Innovation Institute for Artificial Intelligence in Medicine, Zhejiang University for computing resources. We gratefully acknowledge all data contributors and their originating and submitting laboratories for sharing sequences and metadata via GISAID, and the RCoV19 resource of the China National Center for Bioinformation and National Genomics Data Center. We further thank the investigators who generated the published experimental datasets and the authors of the antibody structures deposited in the Protein Data Bank.

## Supplementary Information

Online Resource 1: Supplementary Methods, analyses and protocol distinctions (Methods S1–S10; Tables S1–S12; Figures S1–S6). Cohort composition, functional and temporal benchmarks, serological controls, comparator benchmarks, reporting audits, prior-assisted benchmark runs and cross-antigen probes are provided in this document. Fig. S1, corpus time structure and phylogenetic calibration. Fig. S2, model development: domain adaptation, supervised stability and lineage coverage. Fig. S3, independent serological validation of the embeddings. Fig. S4, cross-antigen boundary: monoclonal, backbone and serum probes. Fig. S5, baselines and output-format alignment on the same split. Fig. S6, deployment cadence, alarm calibration and availability boundary. Batch accounting, submission lag and alarm calibration are reported in Supplementary Methods S8; the triage summary is in the Results text. Table S9 reports the backbone-radius assessment.

