## Supplementary Information for "CoVEvoAgent: linking a quantitative protein language model to traceable LLM reporting for SARS-CoV-2 genomic surveillance"

[*]Correspondence: Qiaojun He (qiaojunhe@zju.edu.cn); Zhan Zhou (zhanzhou@zju.edu.cn)


Supplementary Information: Supplementary Methods, Tables S1–S12 and Figures S1–S6

### Supplementary methods

#### S1. Sequence resources and quality control

Sequences were obtained from the GISAID (Global Initiative on Sharing All Influenza Data) EpiCoV database through its web export interface (gisaid.org). The corpus was frozen at the 2025-07-09 dump of the GISAID spike protein export joined to metadata from the 2019 novel coronavirus resource (RCoV19) on the GISAID accession (EPI_ISL). GISAID access requires registration and agreement to its Database Access Agreement; raw sequences are not redistributed. EPI_ISL duplicates were collapsed before joining, and no record was reweighted or imputed.

The evaluation export (the 2026-09 export named in the main Methods) used the “Nucleotide Sequences (FASTA)” download with filters “Complete” (>29,000 nt) and “Collection date complete”, downloaded on 13–14 September 2026 in 45 date chunks of at most 10,000 records each. Chunk boundaries were date-based rather than random, so each chunk could be checked against GISAID’s displayed Total; the 45 chunks were concatenated only after per-chunk validation. The export contained 416,178 records. Duplicate accessions at the junction of the two archives (1,280) were removed, leaving 414,898 unique records; 149,748 fell in the 10 July 2025–1 September 2026 evaluation window, and 131,381 were RBD-usable after alignment and quality control. Across the S-gene window, 91.5% of records had at most 10% ambiguous bases.

Perplexity was computed by record and by unique haplotype because identifier-level separation did not prevent the same RBD haplotype from occurring in several windows. Unique haplotypes were 20,688, 37,354 and 15,702 in the three development windows; 97.9%, 96.8% and 97.0% of records repeated an existing haplotype.

#### S2. Deep mutational scanning (DMS) label curation and splits

The supervised labels were assembled from published deep mutational scanning (DMS) data covering three assays on three RBD backgrounds: ACE2 binding, RBD expression and LY-CoV1404 escape on Wuhan-Hu-1, Omicron BA.1 and Omicron BA.2 (Starr et al., 2020, 2022); the LY-CoV1404 antibody is described in Westendorf et al. (2022). Each source table was standardized to one row per single amino-acid substitution, background and assay. Let $i$ denote the substitution, $a \in \{\text{binding}, \text{expression}, \text{escape}\}$ the assay and $b \in \{\text{Wuhan-Hu-1}, \text{BA.1}, \text{BA.2}\}$ the background. The label is the published score on its original scale,

$$y_{i,a,b} = s_{i,a,b}^{\text{pub}}, \tag{1}$$

so higher values denote stronger ACE2 binding, higher RBD expression and greater escape, respectively. The three assays are on different scales and are modeled with separate heads.

Mutation coordinates are spike 1-based, and the RBD is defined as spike 319–541. The experimental core, where substitutions were measured, is spike 331–531 (201 aa). Let $W_{319\text{–}330}$ and $W_{532\text{–}541}$ be the Wuhan-Hu-1 wild-type flanks, $R_b(331\text{–}531)$ the background core, and $R_b^{(i)}(331\text{–}531)$ the core carrying substitution $i$. The paired 223-residue model inputs are

$$x_{i,b}^{\text{wt}} = \left[ W_{319\text{–}330} \parallel R_b(331\text{–}531) \parallel W_{532\text{–}541} \right], \qquad x_{i,b}^{\text{mut}} = \left[ W_{319\text{–}330} \parallel R_b^{(i)}(331\text{–}531) \parallel W_{532\text{–}541} \right]. \tag{2}$$

The three backgrounds therefore share the same flanks; the 201-residue core carries the background sequence and, in the mutant input, the substitution.

Before splitting, we removed identity controls, in which the mutant sequence equals the wild-type sequence (603 rows in each of binding and expression; none in escape), and rows without a numeric score (60 binding and 65 expression rows). Each row is uniquely identified by background, substitution and assay. The standardized tables contained 30,382 rows (12,060 binding, 12,060 expression, 6,262 escape); the curated set contained 29,051 labels (11,397 binding, 11,392 expression, 6,262 escape), with all three assays represented on each background.

Positions rather than substitutions were assigned to partitions. The assignment of 164 training, 20 validation and 17 test positions was generated once and frozen, and substitutions inherited their position’s partition; the three partitions share no position, mutation, variant identifier or sequence. The split contained 23,337 training, 2,998 validation and 2,716 test labels. Fifty-one ACE2-binding training labels above 5.0 on the published score scale (0.55% of 9,290 binding training labels; retained range 0.0001–4.92) were then removed under a train-only rule to keep the Huber loss from being dominated by the extreme upper tail, leaving 23,286 training labels and 29,000 labels in total; the validation and test partitions were unchanged. Thus 29,051 is the curated corpus, 23,286 labels were used for training, and 29,000 remained after the train-only exclusion (23,286 training, 2,998 validation, 2,716 test). Five random position re-partitions are reported as a stability check (Fig. S2b) and do not enter any primary value.

For each position $p$ and background $b$, let $\mathcal{I}_{p,b}$ be the escape measurements at that position and background, and $e_{i,b}$ the escape score of substitution $i$. The three label-derived site features are

$$T_{p,b} = \sum_{i \in \mathcal{I}_{p,b}} e_{i,b}, \qquad M_{p,b} = \max_{i \in \mathcal{I}_{p,b}} e_{i,b}, \qquad K_{p,b} = \mathbf{1}[M_{p,b} > 0.5]. \tag{3}$$

These correspond to the columns `site_total_escape` ($T_{p,b}$), `site_max_escape` ($M_{p,b}$) and `is_key_escape_site` ($K_{p,b}$). The no-prior variant sets $T_{p,b} = M_{p,b} = K_{p,b} = 0$, leaving the feature list and input dimension unchanged.

#### S3. Two-stage model and training

Supervised fine-tuning used one H100 80 GB device in bfloat16 without a DeepSpeed configuration. The 14 external features are: raw ESM pseudo-log-likelihood ratio (PLLR), DAPT PLLR and their difference (3); charge, hydrophobicity, volume and polarity differences (4); proline, glycine and cysteine substitution flags (3); a receptor-binding motif (RBM)-site flag for positions 438–506 (1); and the three label-derived site columns `is_key_escape_site`, `site_total_escape` and `site_max_escape` (3), each with a missingness mask. The feature manifest and input dimension were identical across the paired wild-type/mutant (v3) variants (H0, H1 and CoVEvo). The matched-loss prior-assisted run (H1) and CoVEvo used the same manifest, split, paired wild-type/mutant architecture and later loss, so the difference between them is the three site descriptors. The benchmark run (H0; CoVEvo-prior) additionally used the original loss (Huber 1.0, ranking 0.1) and early stopping on validation loss, so H0 vs CoVEvo is a component check, not a prior-only ablation. Table S10 lists the three prior-assisted benchmark runs.

The stage-1 optimizer was AdamW with learning rate $2 \times 10^{-4}$, weight decay 0.01 and gradient clipping 1.0 under the Hugging Face Trainer defaults (linear decay, no warmup). The schedule allowed three epochs (approximately 22,600 steps) with an 8,000-step cap; validation loss was lowest at step 5,500, and early stopping at 500-step evaluation intervals selected that checkpoint. Approximately 0.93% of parameters were trainable. The effective batch followed

$$B_{\text{eff}} = B_{\text{dev}}\, n_{\text{proc}}\, n_{\text{accum}}, \tag{4}$$

with $B_{\text{dev}} = 32$, $n_{\text{proc}} = 4$ and $n_{\text{accum}} = 1$.

For stage 2, each substitution was represented by eight 1,280-dimensional channels (mutant global state, global difference, wild-type and mutant mutation-site states, their difference, wild-type and mutant local means over $\pm 8$ residues, and their difference), concatenated with the 14 external features and their 14 missingness masks plus two 16-dimensional embeddings (assay and target), giving a 10,300-dimensional fused vector.

#### S4. Summary metrics and evaluation checks

The primary within-target series in Fig. 1c comes from the no-prior retrain, evaluated on the position-holdout split in which the three label-derived site columns are set to zero. The later position fold excluded the 87 positions that had appeared in any development-era test split, retrained the no-prior model on the lockbox training positions with validation-based early stopping (best checkpoint 900) and scored the held-out test positions once (Table S12). On 2,873 held-out test labels, within-target correlations were 0.660 for binding, 0.542 for expression and 0.268 for escape (0.231/0.220/0.354 across BA.1/BA.2/Wuhan-Hu-1); pooled values were 0.658, 0.547 and 0.435.

The 22-condition antibody panel contains 19 monoclonal antibodies and three cocktails, all profiled on the Wuhan-Hu-1 RBD in published yeast-display escape maps from the Rockefeller RBD-MAP collection in the Sequence Read Archive (SRA) BioProject PRJNA639956. The conditions come from five published panels: seven Rockefeller antibodies and LY-CoV016 (Greaney et al., Nat Commun 2021), eight COV2 antibodies and CR3022 (Greaney et al., Cell Host Microbe 2021), REGN10933, REGN10987 and LY-CoV016 (Starr et al., Science 2021), LY-CoV555 and its cocktail (Starr et al., Cell Rep Med 2021) and the 2196+2130 cocktail (Dong et al., Nat Microbiol 2021). Cocktail labels are measured cocktail selections, not averages of single-antibody labels. Per-condition $n$ ranged from 262 to 265 held-out substitutions. The panel was evaluated with the antibody-aware CoVEvo-panel model (29 features, including an 11-antibody epitope-distance vector), which was trained on the panel training split and evaluated on the panel test split. It is a separate model, not the single-antibody CoVEvo escape head. The 22 values are reported in Table S3; the mean and range are descriptive, and no condition was selected as a positive control after seeing the results. For the 22-condition panel, escape labels are from the Rockefeller RBD-MAP aggregate `escape_fracs.csv`; 7 conditions match the original panel supplements exactly, 6 are reanalyses of the same measurements, and 9 differ from the panel-specific published supplements. The 11-antibody epitope-distance vector used PDB entries 7K8S, 6XCM, 7K8V, 7K8X, 7K8Z, 7K90, 7C01, 6XDG, 7L3N and 6W41. The LY-CoV1404 epitope-distance prior and the Fig. 3d structural panel used PDB 7MMO.

#### S5. Functional landscapes and temporal comparisons

The functional landscape is a mutation-by-background matrix of predicted binding, expression and escape; the CoVEvo-prior composite score is an equal-weight $z$-score sum of the three channels after sign alignment, and it is a ranking score, not a calibrated probability. The landscape panels are descriptive: no clustering or smoothing was applied, and empty cells were not imputed.

The prevalence benchmark compares one fixed model ranking (DAPT $\rho$ 0.292) with prevalence references of different recency: 7.5 weeks, 1 year and 3.5 years. The 7.5-week reference is the least stale and the strongest; the 3.5-year reference is the training-era snapshot.

#### S6. Serological analyses

Distance and alignment statistics are defined here; the main text reports the corresponding associations. Embedding distances were cosine distances,

$$d_{\cos}(u, v) = 1 - \frac{u \cdot v}{\|u\| \, \|v\|}, \tag{5}$$

and were compared with titer-derived distances using Spearman correlation and Mantel testing, with the Mantel statistic computed on Spearman ranks,

$$r_M = \mathrm{corr}\bigl(\{d_{ij}\}, \{t_{ij}\}\bigr), \qquad i < j, \tag{6}$$

and $p$-values obtained by permuting the labels of one distance matrix. Procrustes alignment centered both maps, scaled each to unit Frobenius norm and fitted a rotation,

$$\min_{R^\top R = I} \|XR - Y\|_F. \tag{7}$$

The matched-pair control used a partial correlation controlling for Hamming distance,

$$\rho_{ab \cdot c} = \frac{\rho_{ab} - \rho_{ac}\rho_{bc}}{\sqrt{(1 - \rho_{ac}^2)(1 - \rho_{bc}^2)}}. \tag{8}$$

The Wilks 2023 pair set contains 47 pairs across 11 antigens. The cross-era human-serum set contains 13 pairs and the merged set 20 pairs; the two cross-era sets overlap and are not independent cohorts. Shared antigens induce dependence between pairs, so the effective number of independent contrasts is smaller than the pair count. The Mantel $p$-value for the DAPT Wilks table was 0.0012; the other pair sets are reported as point estimates with the same protocol. Procrustes axes are arbitrary after alignment; only relative distances are interpretable. CoVEvo embeddings were extracted from the r1c no-prior adapter (step 1300) with the same layer-33 mean-pool protocol used for the other embeddings.

The output-oriented displacement score was compared with a random-grouping null. The null p95 is the 95th percentile of the corresponding random-grouping distribution. The candidate score is the Spearman correlation between embedding and titer distances; the delivery criteria are that the observed correlation exceed the random-grouping 95th percentile and that the paired embedding-minus-BLOSUM difference have a 95% bootstrap interval excluding zero. The 184-pair control used a two-way bootstrap over antigens and sera (1,000 draws; Methods). Table S5 reports the three pair sets and the output controls separately because they use different pair sets.

#### S7. Comparator diagnostics

E2VD was retrained in our regression and classification formats on the same position-holdout split, with the antibody sequence as input where available. We report both pooled and within-target values because pooling across backgrounds can hide background-specific failure. The comparator's official pooled values (binding 0.870, expression 0.844, escape 0.697) were computed on its own data and folds; they are reference values, not pass/fail criteria for our split. The E2VD escape per-target values are near zero and the pooled value is $-0.029$; this is a property of the comparator's output format, not evidence that escape is easy.

The output-format alignment compares regression $\rho$ (bars) and classification AUC (dashes) for E2VD and CoVEvo. The home benchmark uses the comparator's own data and folds: escape ten-fold validation AUC 0.861 ± 0.006 with their PLM against 0.858 ± 0.008 with ESM2-650M, and expression five-fold test correlation 0.858 against 0.824. The binding/custom-backbone arm is unavailable because the demo rows carry no sequences. Comparator hyperparameters were left at the published defaults except for the regression output layer; no comparator hyperparameter was tuned on our test split. The ± terms are standard deviations across the comparator's official folds; they are not confidence intervals and were not converted into intervals.

#### S8. Surveillance operations

The calibration is a reference distribution over 315 weekly cutoffs. Rising-unit counts are summarized by minimum 0, median 4, p75 7, p90 18, p95 20 and maximum 26. The p95 operating point (20 units) corresponds to about 5% false alarms; the first-draft threshold of 3 would have fired on 65.7% of cutoffs. The three declared software checks are a control week (2024-06-30: 3 rising of 111 evaluated units, silent), a small injection (4 units ramped, 7 rising, silent) and a large injection (22 units ramped, 25 rising, alarm). The alarm is the only entry point and the loop never scores sequences. The replay's candidate universe is fixed at the origin; mutations first observed after the origin are excluded by construction. The same candidate set is scored by all methods, so differences are not due to candidate availability. The calibration is not a system-wide sensitivity estimate.

Across the four retrospective 1,500-record GISAID slices (2021 H2, 2022 H1, 2022 H2 and 2023 H1), QC retained 1,022, 930, 1,379 and 1,375 records (62–92%); every discarded record was logged with its reason. Collection-to-submission lag had a median of 3 weeks and a 90th percentile of 27 weeks (Fig. S6c); using submission-aware rather than naive date accounting changed the recorded association by +0.175 in Spearman $\rho$, +0.101 in Jaccard overlap and +0.118 in top-1 overlap.

#### S9. Reporting system and audit stress tests

The real-error cards each contained six claims from one real brief; 36 cards carried a real defect (32 unsupported-threshold cards and 4 fabricated-internal-citation cards) and 64 were clean, and no numerical error was injected. Threshold and citation results are reported per card-by-repeat test, with three repeated runs per model (96 threshold card-by-repeat tests, 12 citation card-by-repeat tests and 192 clean card-by-repeat tests). The multi-source stress test used the same four batches, each contributing 25 cards (100 in total), built from a rendered surveillance report and the corresponding `risk_rank` and `qc` ledgers. All conditions used three repeated runs per model, and policy labels were used as the reference because no human gold labels were collected.

On the multi-source set, a two-role condition added an auditor that could accept or return the analyst's proposed action. Single-agent accuracy was 0.907, 0.907, 0.977 and 0.950 for DeepSeek-V4.1-Flash, Qwen3.8-27B, ChatGPT-6 Luna and ChatGPT-6.1 Sol; the auditor reduced it to 0.553, 0.287, 0.430 and 0.823, with the loss concentrated in provenance, cross-table, and scope items (temporal and DAPT-gate subclasses; Fig. 5d). Role decomposition therefore did not improve action selection in this stress test.

With 36 defects among 100 cards, the audit's Wilson intervals are wide; the cards are a stress test, not an estimate of defect prevalence in deployed briefs. Prompt templates, decoding parameters and card manifests are retained in the released audit artifact.

The eight-versus-eleven-tool comparison is reported in Table S7 Panel B: coverage-window statements increased from 0/12 to 10/12 and pre-scoring-loss statements from 7/12 to 12/12, while required abstentions remained 12/12; unsupported claims were 1/428 and 3/397 and provenance ratios 0.998 and 0.992. The eleven-tool arm adds `ingest_qc`, `frequency_trajectory` and `retrieve_haplotypes` (Table S12).

**Case record.** Batch 2022 H2 (`w2022H2a`) contains 1,379 sequences and 37 unique RBD mutations. For K444M, the tool layer returns risk_z 1.399, LY-CoV1404 escape z 4.131, DAPT-PLLR decile 0.879 against the 0.95 gate, a batch count of 1 (0.07%) and an observed frequency of $1.3 \times 10^{-5}$. The brief lists K444M with the highest risk_z and escape z 4.131, reports that 27 of 38 lineage-defining mutations fall in the plausibility decile, and abstains on L455S because it was not measured. K444M passes the fitness and escape gates but not the plausibility gate; the brief keeps it as a ranked, single-antibody escape candidate.

DeepSeek-V4.1-Flash was accessed through the chat-completions endpoint with the alias `deepseek-chat`, temperature 0.0 and automatic tool choice. The alias resolved to `deepseek-flash` on 2026-09-20; the recorded runs stored no response model field or system fingerprint, so the exact served snapshot cannot be reconstructed. Qwen3.8-27B was served locally with vLLM 0.33.0 (8-bit floating point (FP8), thinking disabled). ChatGPT-6 Luna and ChatGPT-6.1 Sol were accessed through an OpenAI-compatible endpoint. The audit APIs exposed no sampling seed, so the three repeats characterize deployment variability. The audits characterize these four deployments, and the 100-card sets support aggregate comparisons only.

#### S10. Cross-antigen probes

Raw ESM2 site pseudo-log-likelihood ratio (PLLR) was positive for H3N2 (31/31; mean $\rho = 0.118$), H5N1 (7/9; 0.021), RSV F (6/7; 0.051) and rabies G (6/8; 0.054), and negative for Lassa GPC (2/6; $-0.014$); the SARS-CoV-2 RBD row was null ($\rho = 0.0113$, $n = 778$, $p = 0.75$), and virus-level Benjamini–Hochberg correction left no row significant (Fig. S4a). The monoclonal-versus-serum contrast did not replicate across antigens: H5N1 sera were 11/13 positive (0.093), RSV F sera 5/5 (0.106), and H3N2 Perth09 sera 0/20 ($-0.110$; Fig. S4c). A supervised-head probe across 14 backbones (71.4–100% identity) found the binding head’s advantage over the zero-shot channel concentrated at or above 89.6% identity (+0.420) and +0.103 below it; the head won 11 of 14 backbones (Fig. S4b; Table S9). These are raw-model and single-head probe results.

### Supplementary tables

#### Table S1: Sequence corpus, evaluation windows and attrition.

**Panel A. Windows.**

| Partition | RBD records | Unique haplotypes | Dominant lineages | Role |
|---|---:|---:|---|---|
| Adaptation window (Dec 2019–Dec 2022) | 968,154 | 20,688 | Delta 30.7%; BA 49.6% | DAPT training |
| Temporal-validation window (2023) | 1,171,305 | 37,354 | XBB.1.5 25.2%; EG.5 14.2% | Validation; PPL |
| Test window (Jan 2024–Jul 2025) | 522,535 | 15,702 | JN.1 47.7%; KP.3.1.1 15.3%; XEC 8.5% | Test; PPL |
| 2026-09 export (Jul 2025–Sep 2026) | 131,381 | — | — | Evaluation only |

**Panel B. Attrition from raw records to the windowed resource.**

| Step | Input | Output | Removed |
|---|---:|---:|---:|
| Raw spike records | 17,439,965 | 17,439,965 | 0 |
| Duplicate EPI_ISL | 17,439,965 | 17,438,921 | 1,044 |
| No metadata match | 17,438,921 | 17,366,274 | 72,647 |
| Collection-date filter | 17,366,274 | 17,366,198 | 76 |
| Human host | 17,366,198 | 17,345,552 | 20,646 |
| Length $\geq$1,200 | 17,345,552 | 16,941,971 | 403,581 |
| Unknown residues $\leq$5% | 16,941,971 | 13,856,876 | 3,085,095 |
| Routed to train/valid/test | 13,856,876 | 12,086,202 / 1,233,288 / 537,386 | — |
| Train $\cap$ balanced | 12,086,202 | 1,000,000 | 11,086,202 |
| Extraction + QC + dedup | — | 968,185 / 1,171,324 / 522,541 | — |
| Prefix audit | — | 968,154 / 1,171,305 / 522,535 | 56 |

Panel A: RBD records after quality control. Unique haplotypes are distinct RBD sequences within each window; 97.9%, 96.8% and 97.0% of records in the first three windows repeat an existing haplotype. DAPT = domain-adaptive pretraining. Dominant lineages are percentages of classified sequences. PPL = masked-token perplexity. Panel B: the 968,154 training records are a balanced subsample of 12,086,202 training-window accessions. Counts are accessions. Table S2 uses first-window unique haplotypes; Table S1 reports all unique haplotypes in each window.

#### Table S2: Domain adaptation: masked-token prediction and zero-shot ProteinGym.

**Panel A. Masked-token perplexity (lower is better).**

| Window | $n$ | Raw PPL | DAPT PPL | $\Delta$ PPL |
|---|---:|---:|---:|---:|
| Temporal validation (records) | 1,171,305 | 16.00 | 1.056 | −14.94 |
| Temporal validation (unique haplotypes) | 35,364 | 16.05 | 1.13 | −14.92 |
| Test (records) | 522,535 | 16.09 | 1.400 | −14.69 |
| Test (unique haplotypes) | 13,996 | 16.09 | 1.41 | −14.68 |

**Panel B. ProteinGym zero-shot (Spearman $\rho$, higher is better).**

| Assay | $n$ | Raw $\rho$ | DAPT $\rho$ | $\Delta\rho$ |
|---|---:|---:|---:|---:|
| Binding | 3,802 | −0.018 | 0.440 | +0.458 |
| Expression | 3,798 | 0.021 | 0.398 | +0.376 |
| Mpro (off-domain) | 5,725 | 0.106 | −0.079 | −0.185 |
| Other 214 assays | 214 | 0.434 | 0.418 | −0.0155 |

PPL = masked-token perplexity; $\Delta$PPL = DAPT PPL − raw PPL, so negative values indicate improvement; $\rho$ = Spearman correlation against published DMS labels. DAPT = stage-1 adapter before supervised fine-tuning. $n$ = records or unique haplotypes in panel A; unique-haplotype rows use first-window unique haplotypes (sequences not seen in earlier windows); substitutions for binding, expression and Mpro, and assays for the 214-assay row in panel B. Mpro is an off-domain control.

#### Table S3: Twenty-two-condition antibody panel evaluated with the antibody-aware CoVEvo-panel model.

| Condition | Type | $n$ | Spearman $\rho$ |
| --- | --- | --- | --- |
| *Monoclonal antibodies (mAb)* | | | |
| C002 | mAb | 265 | 0.197 |
| C105 | mAb | 265 | 0.041 |
| C110 | mAb | 265 | −0.162 |
| C121 | mAb | 265 | −0.013 |
| C135 | mAb | 265 | 0.021 |
| C144 | mAb | 265 | −0.027 |
| COV2-2050 | mAb | 265 | 0.004 |
| COV2-2082 | mAb | 262 | −0.015 |
| COV2-2094 | mAb | 265 | 0.013 |
| COV2-2096 | mAb | 264 | 0.136 |
| COV2-2479 | mAb | 263 | 0.011 |
| COV2-2499 | mAb | 265 | 0.023 |
| COV2-2677 | mAb | 265 | −0.002 |
| COV2-2832 | mAb | 262 | −0.002 |
| CR3022 | mAb | 263 | −0.109 |
| LY-CoV016 | mAb | 264 | 0.213 |
| LY-CoV555 | mAb | 262 | 0.132 |
| REGN10933 | mAb | 264 | 0.137 |
| REGN10987 | mAb | 264 | −0.122 |
| *Cocktails* | | | |
| 2196+2130 | Cocktail | 264 | 0.242 |
| LY-CoV555+LY-CoV016 | Cocktail | 262 | −0.014 |
| REGN10933+REGN10987 | Cocktail | 264 | 0.081 |
| Mean | | | 0.036 |
| Range | | | −0.162 to 0.242 |

Predicted escape from the antibody-aware CoVEvo-panel model (29 features, including an 11-antibody epitope-distance vector), not the single-antibody escape head. Within-condition Spearman correlations between predicted and measured escape for 19 monoclonal antibodies and three cocktails on the Wuhan-Hu-1 RBD background. Mean 0.036; range −0.162 to 0.242; 13 of 22 conditions positive. $n$ = held-out substitutions per condition.

#### Table S4: Temporal and prevalence benchmarks.

**Panel A. Four-origin temporal comparison.**

| Origin | $n$ | CoVEvo-prior composite $\rho$ | DAPT $\rho$ | 8-week growth $\rho$ | Partial $\rho$ |
| --- | --- | --- | --- | --- | --- |
| 2021-06 | 284 | 0.057 | −0.221 | 0.551 | 0.034 |
| 2021-12 | 333 | 0.005 | −0.121 | 0.489 | −0.024 |
| 2022-06 | 364 | 0.025 | −0.122 | 0.533 | −0.002 |
| 2022-12 | 366 | 0.152 | −0.174 | 0.406 | 0.095 |

**Panel B. Prevalence reference recency.**

| Prevalence reference | Prevalence $\rho$ | DAPT $\rho$ (fixed) | $\Delta\rho$ | 95% CI |
| --- | --- | --- | --- | --- |
| 7.5 weeks | 0.747 | 0.292 | −0.454 | −0.542 to −0.362 |
| 1 year | 0.592 | 0.292 | −0.297 | −0.398 to −0.190 |
| 3.5 years | 0.118 | 0.292 | +0.175 | +0.050 to +0.301 |

Panel A: within-origin Spearman correlation with realized frequency gain; $n$ = rare-cohort substitutions; CoVEvo-prior composite = equal-weight $z$-sum of binding, expression and escape; DAPT = DAPT-PLLR channel; partial $\rho$ controls 8-week growth. Panel B: one fixed DAPT ranking ($\rho$ 0.292) against prevalence references of different recency. $\Delta\rho$ is the paired block-bootstrap mean (2,000 draws over 528 candidate-carrying clusters; 698 frozen co-occurrence blocks with pairwise $\phi \geq 0.9$). CI = 95% bootstrap interval.

#### Table S5: Serological embeddings and output controls.

**Panel A. Embedding distance versus titer-derived antigen distance.**

| Pair set | $n$ pairs | Raw $\rho$ | DAPT $\rho$ | CoVEvo-prior $\rho$ | CoVEvo $\rho$ |
|---|---|---|---|---|---|
| Wilks 2023 | 47 | 0.650 | 0.440 | 0.606 | 0.575 |
| Cross-era human serum | 13 | 0.694 | 0.813 | 0.807 | 0.832 |
| Cross-era merged | 20 | 0.568 | 0.885 | 0.658 | 0.681 |

**Panel B. Output-oriented displacement score against a random-grouping null.**

| Output set | Pairs | Embedding $\rho$ | BLOSUM $\rho$ | Null p95 |
|---|---|---|---|---|
| Frozen Wilks | 47 | 0.440 | 0.283 | 0.33 |
| Cross-era merged | 153 | 0.329 | −0.012 | 0.354 |
| Human-serum subset | 55 | 0.126 | −0.298 | 0.578 |

Panel A: Spearman correlation between embedding cosine distance and titer-derived antigenic distance; CoVEvo-prior = the prior-assisted benchmark model (H0); CoVEvo = primary model (no prior). Panel B: output-oriented displacement score; null p95 is the 95th percentile of the corresponding random-grouping distribution. Panel pair sets differ.

#### Table S6: Comparator benchmarks.

**Panel A. Within-target regression on the shared position-holdout split.**

| Method | Information | Assay | BA.1 | BA.2 | Wuhan |
|---|---|---|---|---|---|
| CoVEvo (no prior) | no prior | Binding | 0.735 | 0.677 | 0.585 |
| CoVEvo (no prior) | no prior | Expression | 0.721 | 0.736 | 0.556 |
| CoVEvo (no prior) | no prior | Escape | 0.224 | 0.153 | 0.120 |
| CoVEvo-prior | site priors | Binding | 0.720 | 0.675 | 0.603 |
| CoVEvo-prior | site priors | Expression | 0.687 | 0.697 | 0.537 |
| CoVEvo-prior | site priors | Escape | 0.230 | 0.084 | 0.0106 |
| E2VD (regression) | antibody sequence | Binding | 0.226 | 0.150 | 0.222 |
| E2VD (regression) | antibody sequence | Expression | 0.381 | 0.353 | 0.194 |
| E2VD (regression) | antibody sequence | Escape | $\approx 0$ | $\approx 0$ | $\approx 0$ |

**Panel B. Comparator’s own benchmarks.**

| Endpoint | Custom representation | ESM2 representation | Folds/$n$ |
|---|---|---|---|
| Escape validation AUC | 0.861 ± 0.006 | 0.858 ± 0.008 | 10 folds |
| Expression test correlation | 0.858 ± 0.004 | 0.824 ± 0.009 | 5 folds |
| Binding correlation | NA | 0.830 | — |
| Binding Spearman | NA | 0.729 | — |

Panel A: within-target Spearman on the shared position-holdout split; only background-specific values are reported. no-prior = three label-derived site features set to zero; CoVEvo-prior = the prior-assisted benchmark model (H0) with label-derived site priors; antibody sequence = E2VD input. E2VD was retrained in our regression (panel A) and classification (Fig. 2b) formats. E2VD escape per-target values are near zero; pooled −0.029. Panel B: ± = standard deviation across the comparator’s official folds. NA: no sequences in the comparator’s demo rows.

#### Table S7: Reporting audits: reporting modes and tool-count comparison.

**Panel A. Reporting modes.**

| Mode | Briefs | Claims | Unsupported | Abstention stated |
|---|---:|---:|---:|---:|
| Deterministic template | 4 | 440 | 5 | 0/4 |
| LLM with artifacts in context | 12 | 313 | 0 | 12/12 |
| LLM with eight guarded tools | 12 | 416 | 1 | 12/12 |

**Panel B. Eight-tool versus eleven-tool comparison.**

| Statement type | Eight-tool arm | Eleven-tool arm |
|---|---:|---:|
| Coverage-window statements | 0/12 | 10/12 |
| Pre-scoring-loss statements | 7/12 | 12/12 |
| Recorded provenance ratio | 0.998 | 0.992 |
| Unsupported numerical claims | 1/428 | 3/397 |
| Required-abstention statements | 12/12 | 12/12 |

Four retrospective 1,500-record GISAID slices. Each LLM condition used three repeated runs per slice, so the 12 briefs come from four batches. Unsupported = numerical claims without a supporting artifact. Provenance ratio = share of numerical claims traced to a tool call. Panel B: 12 briefs per arm; coverage-window and pre-scoring-loss values are counts of briefs, provenance ratio is the share of numerical claims traced to a tool call, and unsupported claims are counts over 428 and 397 numerical claims.

#### Table S8: Audit stress tests by model.

**Panel A. Accuracy by audit set.**

| Model | C5 threshold | C5 citation | C5 clean FP | C3 single | C3 two-role |
|---|---:|---:|---:|---:|---:|
| DeepSeek-V4.1-Flash | 1.00 | 0.58 | 0 | 0.907 | 0.553 |
| Qwen3.8-27B | 1.00 | 0.25 | 0 | 0.907 | 0.287 |
| ChatGPT-6 Luna | 0.94 | 1.00 | 0.073 | 0.977 | 0.430 |
| ChatGPT-6.1 Sol | 1.00 | 1.00 | 0 | 0.950 | 0.823 |

**Panel B. Two-role decomposition of the C3 multi-source audit.**

| Model | Analyst correct, final correct | Analyst correct, final wrong | Analyst wrong, final correct | Analyst wrong, final wrong |
|---|---:|---:|---:|---:|
| DeepSeek-V4.1-Flash | 163 | 111 | 3 | 23 |
| Qwen3.8-27B | 75 | 193 | 11 | 21 |
| ChatGPT-6 Luna | 123 | 164 | 6 | 7 |
| ChatGPT-6.1 Sol | 247 | 38 | 0 | 15 |

Panel A: C5 (real-error audit), 100 cards (36 defect, 64 clean), three repeated runs; threshold recall over 96 card-by-repeat tests and citation recall over 12. C3 (multi-source audit), 100 cards (25 per batch), three repeated runs; accuracy is exact action match to policy labels. Panel B: 300 records per model (100 cards $\times$ 3 repeats). Of the analyst-correct but final-wrong cases, 108/179/142/35 were correct `reject` actions flipped to `accept`; Qwen and Luna additionally upgraded 14 and 18 correct `qualify` actions to `accept`, and false rejection of a correct `accept` was 1/0/0/0. FP = false positive. Labels are policy-derived. C5 and C3 are separate tasks and are reported separately.

#### Table S9: Backbone-radius assessment: supervised binding head versus zero-shot DAPT PLLR.

| Backbone | Identity (%) | $n$ | Supervised binding $\rho$ | DAPT $\rho$ | $\Delta$ | Expression $\rho$ |
| --- | --- | --- | --- | --- | --- | --- |
| SARS-CoV-2 | 100.0 | 120 | 0.637 | 0.307 | +0.330 | 0.661 |
| AncSARS2c_MAP | 98.0 | 120 | 0.678 | 0.111 | +0.567 | 0.394 |
| GD-Pangolin | 96.0 | 120 | 0.655 | 0.126 | +0.529 | 0.407 |
| AncSARS2a_MAP | 94.0 | 119 | 0.441 | −0.196 | +0.636 | 0.234 |
| RaTG13 | 89.6 | 120 | 0.451 | 0.411 | +0.039 | 0.413 |
| AncAsia_MAP | 87.1 | 120 | 0.422 | 0.058 | +0.364 | 0.472 |
| AncSARS1a_MAP | 82.5 | 119 | −0.008 | −0.179 | +0.171 | 0.161 |
| AncSarbecovirus_MAP | 77.4 | 118 | 0.149 | 0.199 | −0.049 | 0.344 |
| Rs7327 | 76.5 | 120 | 0.115 | 0.100 | +0.016 | 0.217 |
| SARS-CoV-1_PC4-137_PC04 | 75.5 | 120 | 0.308 | −0.057 | +0.365 | 0.177 |
| SARS-CoV-1_Urbani_HP03L | 74.5 | 120 | 0.286 | 0.070 | +0.216 | 0.273 |
| BtKY72 | 73.9 | 120 | 0.118 | 0.380 | −0.262 | NA |
| AncClade2_MAP | 71.6 | 100 | −0.013 | 0.062 | −0.076 | 0.070 |
| BM48-31 | 71.4 | 120 | 0.225 | 0.045 | +0.180 | 0.208 |

14 backbones; identity (%) is identity to the SARS-CoV-2 RBD; $\Delta$ = supervised binding − DAPT; expression $\rho$ available for 13 of 14. Non-SARS backbones use a fixed Wuhan target-ID placeholder. Point estimates are shown; 95% bootstrap intervals are in the source artifact.

#### Table S10: Prior-assisted benchmark runs.

| Run | Descriptive label | What it is | Why it was run | Escape $\rho$ |
| --- | --- | --- | --- | --- |
| H0 | CoVEvo-prior | v3 (paired wild-type/mutant), site priors, original loss | Benchmark with matched comparator runs | 0.230/0.084/0.0106 |
| H1 | prior-assisted v3, rank-on-regression (A-prime) | v3 (paired wild-type/mutant), site priors, later loss | Fix rank-head/regression-head mismatch; clean prior-only contrast | 0.310/0.118/0.118 |
| H2 | v4-escape, epitope features (Stage C) | v4-escape (antibody-aware), site priors, epitope features | Test antibody-aware architecture with explicit epitope features | 0.328/0.150/0.128 |

Within-target Spearman $\rho$ for LY-CoV1404 escape on the shared position-holdout split (BA.1/BA.2/Wuhan-Hu-1). H0 is the same run as CoVEvo-prior. H1 and H2 are development records; H2 uses the antibody-aware v4-escape architecture. v3 denotes the paired wild-type/mutant architecture; v4-escape denotes the antibody-aware architecture; A-prime denotes the rank-on-regression variant.

#### Table S11: Reporting tools and the two tool arms.

| Tool | Function | 8-tool arm | 11-tool arm |
| --- | --- | --- | --- |
| `batch_summary` | Batch size, composition and thresholds | Yes | Yes |
| `ingest_qc` | Pre-scoring loss and the gate that removed it | — | Yes |
| `retrieve_haplotypes` | Nearest indexed haplotypes (documented negative branch) | — | Yes |
| `frequency_trajectory` | Weekly coverage window and direction | — | Yes |
| `list_risk_mutations` | Ranked mutation list | Yes | Yes |
| `get_mutation` | All fields for one mutation | Yes | Yes |
| `calibration_metrics` | Gate calibration and enrichment | Yes | Yes |
| `prevalence_baseline` | Prevalence-only reference | Yes | Yes |
| `surveillance_caveats` | Declared caveats and scope limits | Yes | Yes |
| `lineage_distances` | Distance to known lineages | Yes | Yes |
| `compute_ratio` | Ratio of two numbers already in the ledger | Yes | Yes |

The 8-tool arm is the legacy toolset; the 11-tool arm adds `ingest_qc`, `frequency_trajectory` and `retrieve_haplotypes`. The coverage-window and pre-scoring-loss gains are attributable to the first two; `retrieve_haplotypes` is retained as a documented negative.

### Table S12: Lockbox positions.

**Test positions (20).**

| | | | | | | | | | |
|---|---|---|---|---|---|---|---|---|---|
| 354 | 370 | 384 | 394 | 395 | 411 | 416 | 419 | 442 | 445 |
| 457 | 474 | 478 | 495 | 496 | 503 | 507 | 516 | 521 | 525 |

**Validation positions (20).**

| | | | | | | | | | |
|---|---|---|---|---|---|---|---|---|---|
| 334 | 345 | 352 | 358 | 364 | 375 | 390 | 391 | 414 | 423 |
| 430 | 446 | 461 | 471 | 479 | 491 | 500 | 501 | 515 | 517 |

Positions are spike 1-based. The 87 excluded positions are the union of positions that appeared in any development-era test split; the 20 test and 20 validation positions were drawn from the remaining 114 with seed 20240913. Training may include other development-split positions; only the 20 test and 20 validation positions are locked. Rows: 23,204 training, 2,923 validation and 2,873 test labels. The no-prior model was retrained on these training rows; validation Spearman selected checkpoint 900, and the test rows were scored once.

### Supplementary figures

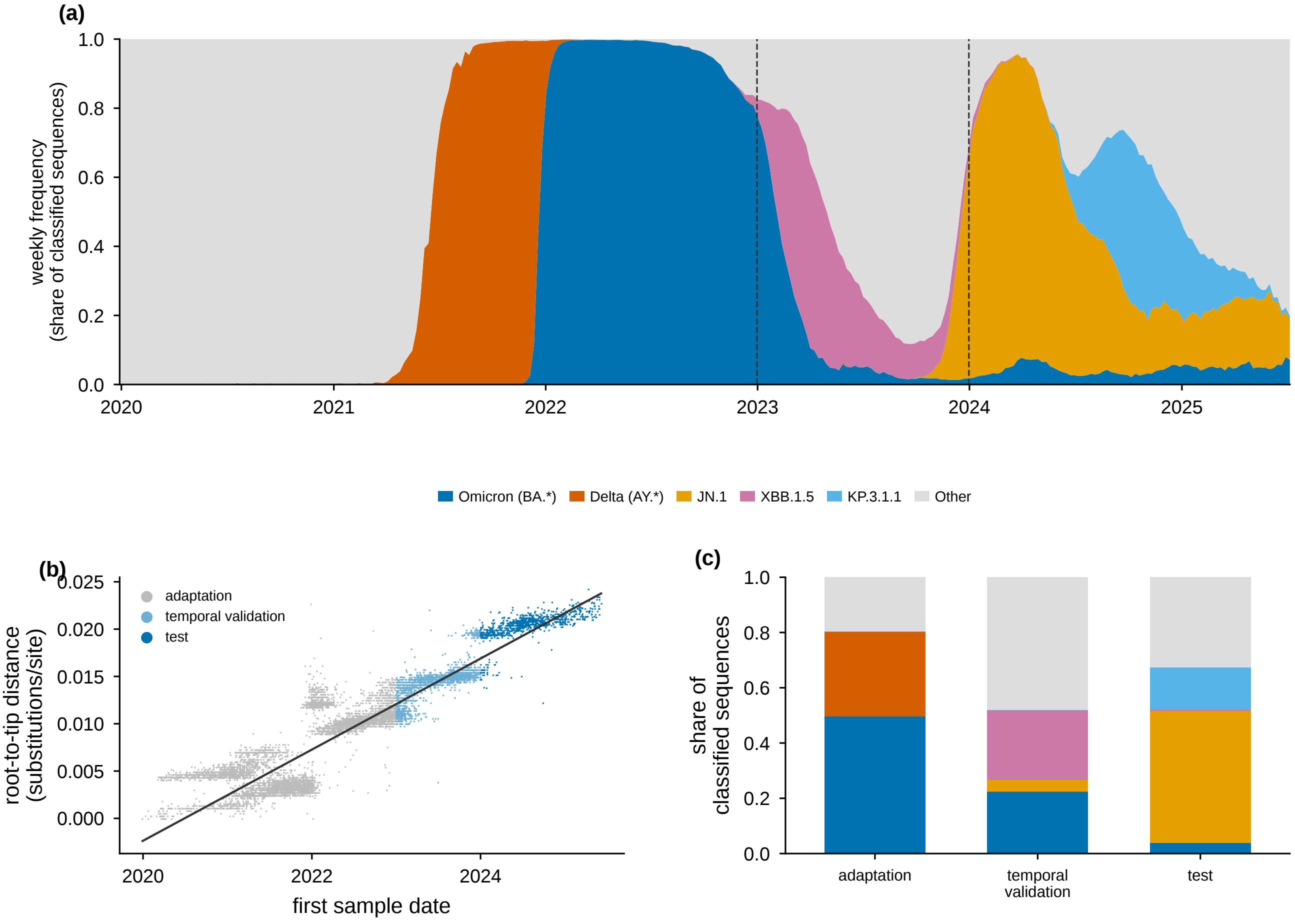


#### Figure S1. Corpus time structure and phylogenetic calibration.

**(a)** Weekly lineage composition of the analysed GISAID spike corpus, December 2019 to July 2025; dashed lines mark the adaptation/temporal-validation (2022-12-31) and temporal-validation/test (2023-12-31) boundaries. Dominant-lineage shares are in Table S1.

**(b)** Root-to-tip distance against first sample date for 10,841 time-calibrated nucleotide tips (7,656 adaptation, 2,272 temporal validation and 913 test), coloured by partition. The fitted line has slope 0.004813 substitutions per site per year ($R^2 = 0.840$, Pearson $r = 0.917$).

**(c)** Lineage composition of the three windows; colours as in (a).

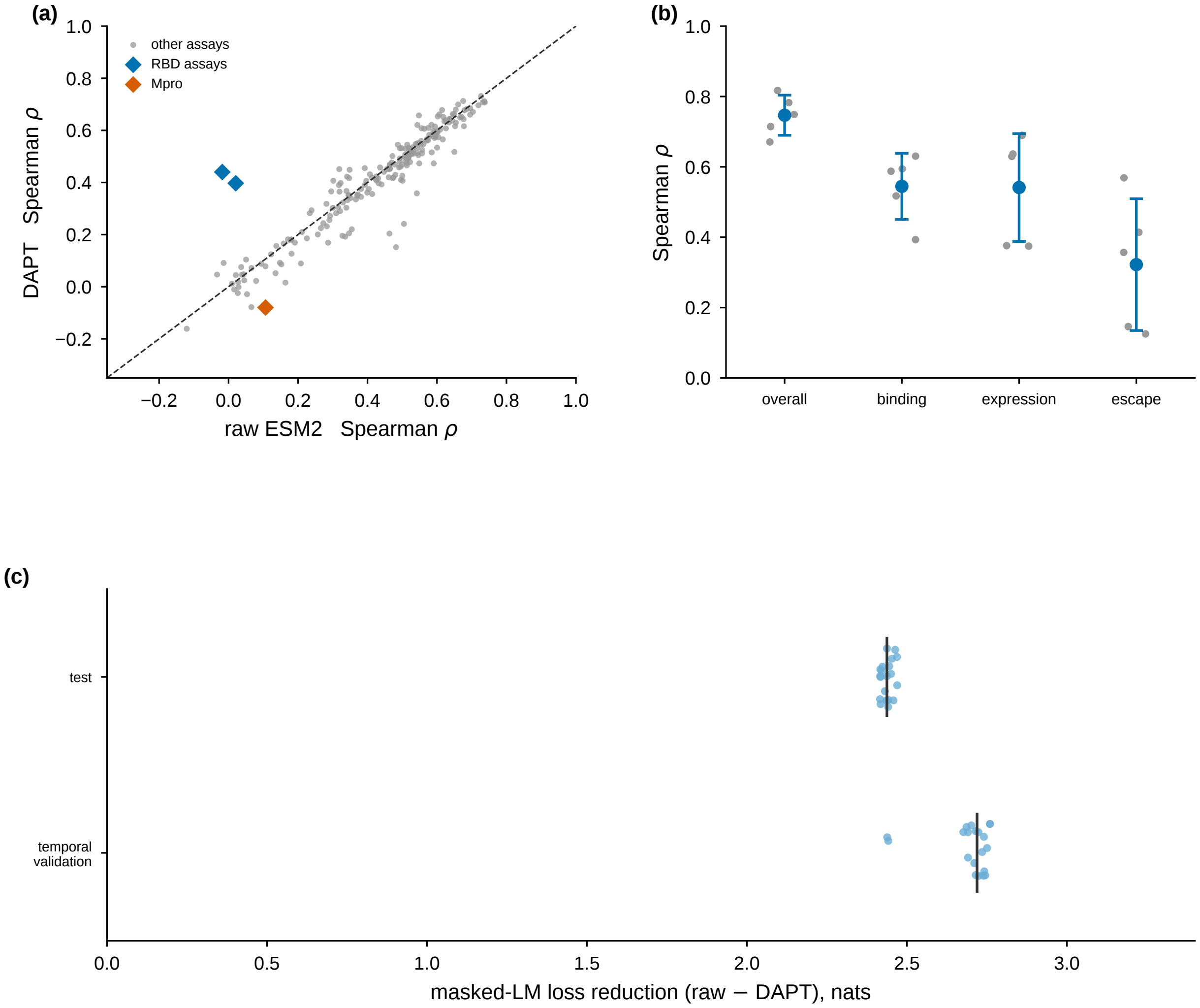


**Figure S2. Model development: domain adaptation, supervised stability and lineage coverage.**

**(a)** ProteinGym sweep of the pre-SFT DAPT model against raw ESM2, one point per assay. Blue diamonds are the two Starr-2020 RBD assays ($-0.018 \rightarrow +0.440$ binding; $+0.021 \rightarrow +0.398$ expression), orange is the off-domain Mpro control ($+0.106 \rightarrow -0.079$), and grey points are the remaining 214 assays.

**(b)** Five position-split seeds for the CoVEvo-prior model; dots are seeds and bars are mean ± s.d. (overall $0.747 \pm 0.057$; binding $0.544 \pm 0.094$; expression $0.541 \pm 0.153$; escape $0.322 \pm 0.187$).

**(c)** Masked-LM loss reduction (raw − DAPT) for the 20 most represented lineages by record count in each window; each dot is a lineage and the black line is the median. All 20 improve in both windows (median 2.72 nats for temporal validation and 2.44 nats for test).

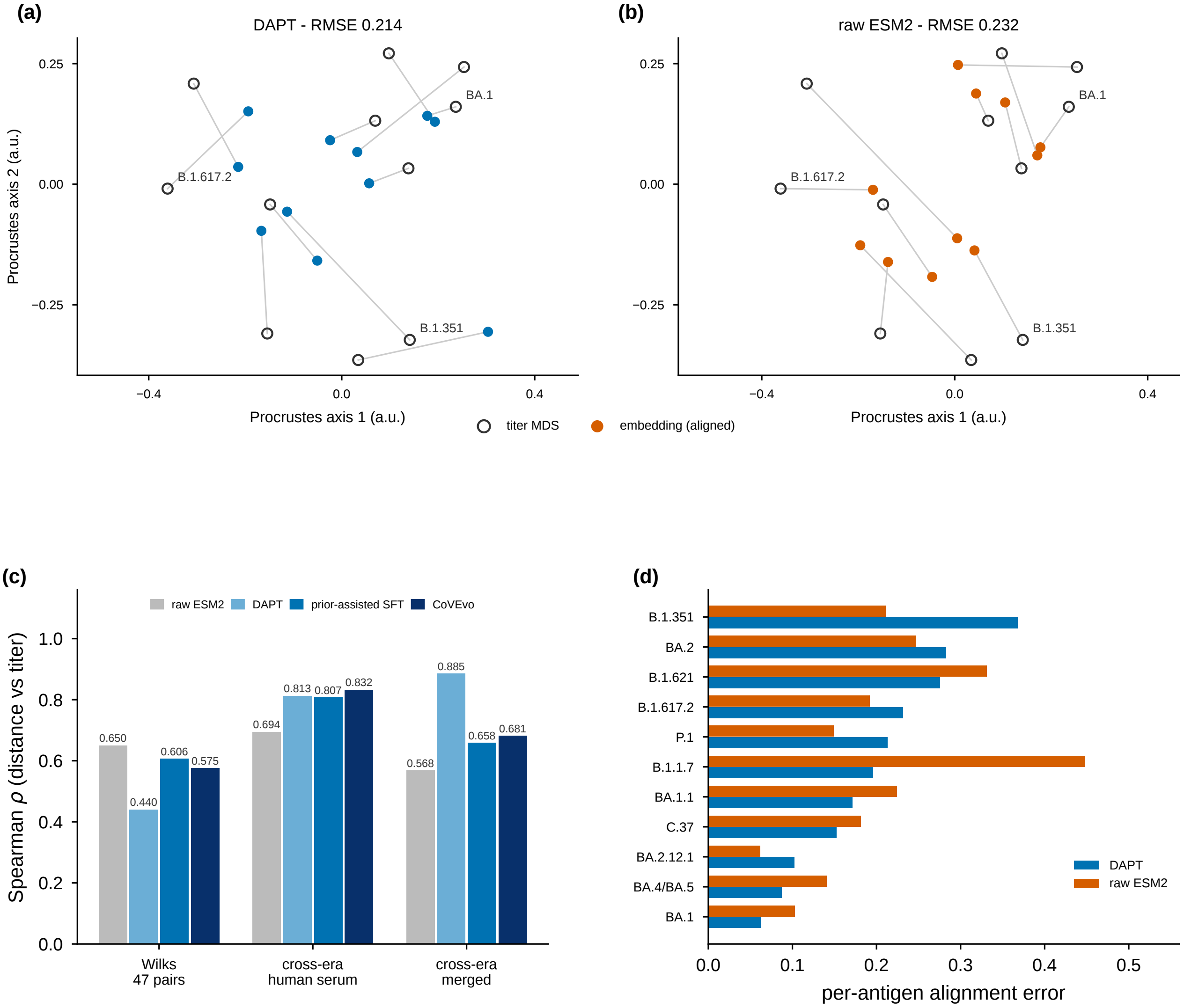


#### Figure S3. Independent serological validation of the embeddings.

**(a, b)** Procrustes alignment for the DAPT (a) and raw (b) embeddings: hollow circles are the titer-derived MDS map, filled circles the aligned embedding, and lines the per-antigen displacement. DAPT RMSE 0.214 (MAE 0.195, maximum 0.368) against 0.232 for raw ESM2, over 11 antigens and 47 pairs.

**(c)** Spearman correlation between embedding distance and titer-derived antigen distance for three pair sets and four embeddings; values are in Table S5.

**(d)** Per-antigen alignment error for both embeddings. The DAPT value in (c) is from the independent validation run (Mantel $p = 0.0012$).

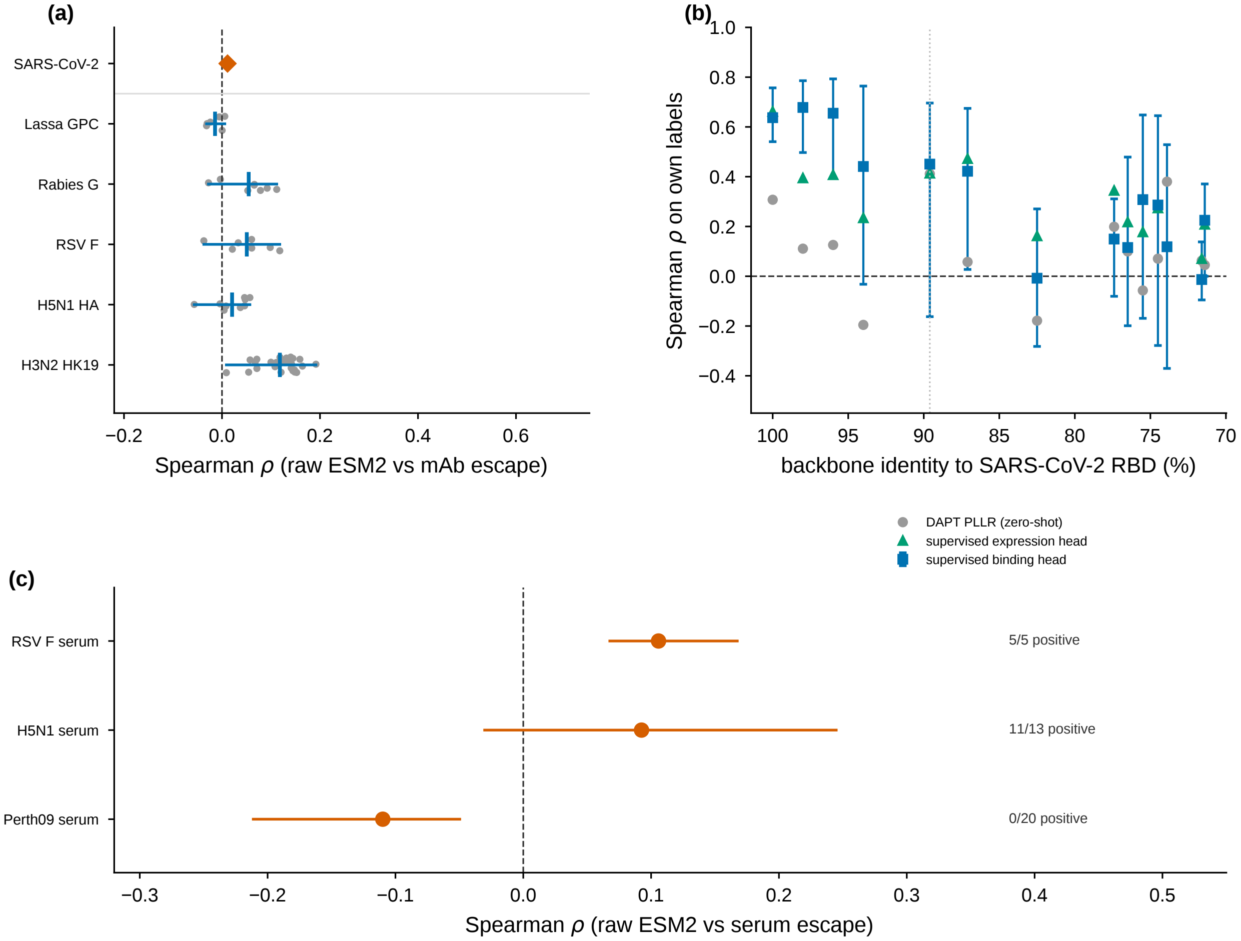


#### Figure S4. Cross-antigen boundary: monoclonal, backbone and serum probes.

**(a)** Raw-ESM2 site PLLR against monoclonal escape outside SARS-CoV-2: H3N2 HK19 31/31 positive (mean +0.118), H5N1 7/9 (+0.021), RSV F 6/7 (+0.051), rabies G 6/8 (+0.054), Lassa GPC 2/6 (−0.014); the SARS-CoV-2 RBD pooled row is +0.0113 ($n = 778$, $p = 0.75$). Each dot is one antibody selection; the bar is the range and the tick the mean. Benjamini–Hochberg (BH) correction at the virus level leaves no row significant.

**(b)** Backbone-radius probe: sensitivity of the supervised binding head and the zero-shot PLLR channel across 14 backbones (71.4–100% identity to SARS-CoV-2 RBD). At or above 89.6% identity the supervised head gains a mean $\Delta$ of +0.420 ($n = 5$), below +0.103; it wins 11/14 backbones. The expression head is shown for the 13 backbones with labels.

**(c)** Serum arm: H3N2 Perth09 0/20, H5N1 11/13 and RSV F 5/5 positive; points are means and bars are ranges. Exact values for (a) and (c) are in Supplementary Methods S10; backbone point estimates are in Table S9; 95% bootstrap intervals are in the source artifact.

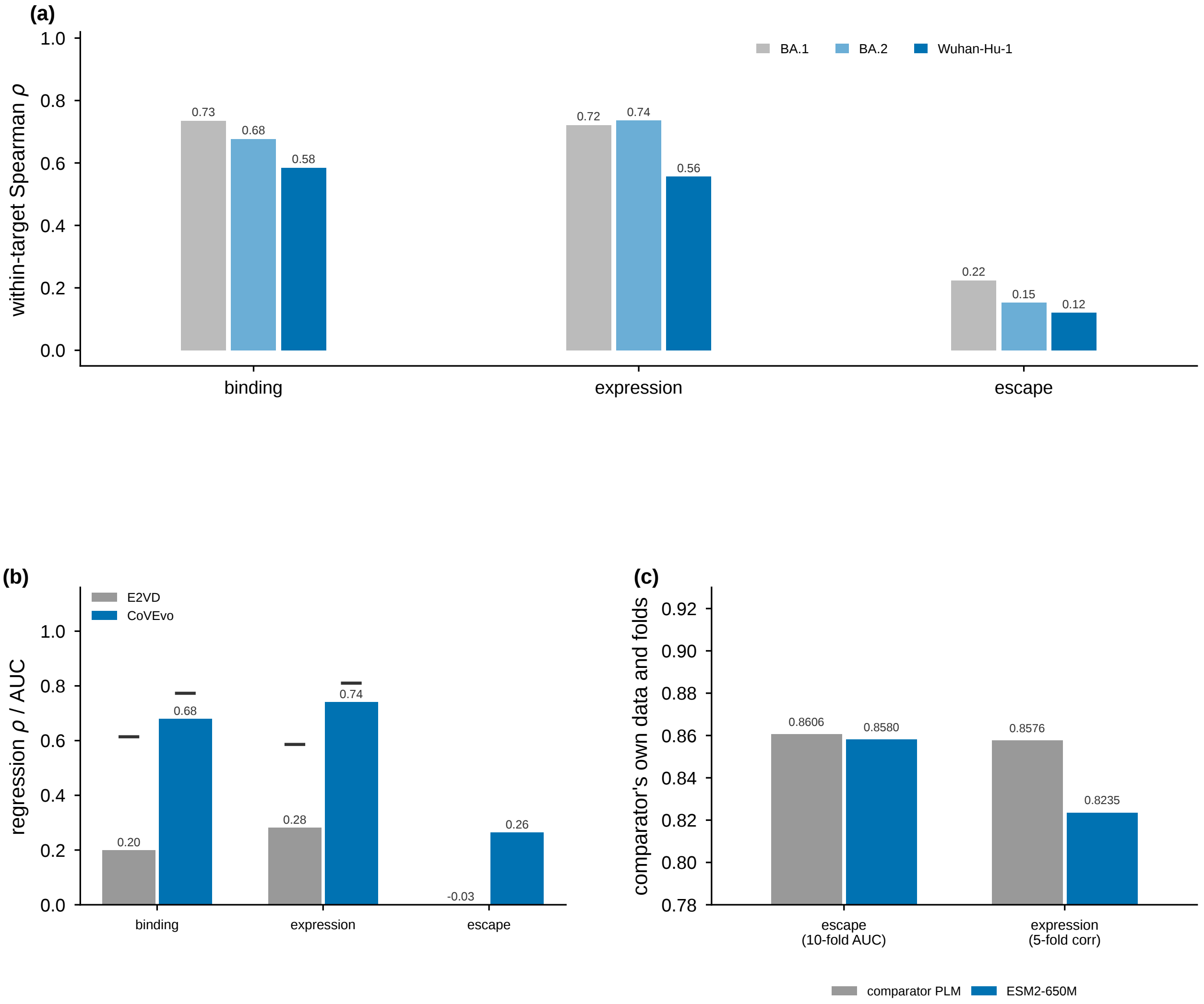


#### Figure S5. Comparator benchmarks on the same split.

**(a)** Within-target Spearman $\rho$ for CoVEvo in the comparator comparison, in three backgrounds (BA.1, BA.2, Wuhan-Hu-1) for binding, expression and escape.

**(b)** Output-format alignment: regression $\rho$ (bars) and binding/expression classification AUC (dashes) for E2VD and CoVEvo; escape bars only.

**(c)** Reproduction and backbone controls on the comparator’s own data and folds: escape ten-fold validation AUC $0.861 \pm 0.006$ with their PLM against $0.858 \pm 0.008$ with ESM2-650M, and expression five-fold test correlation 0.858 against 0.824. Pooled comparator values are in Results; the E2VD official 0.870 / 0.844 / 0.697 are in Supplementary Methods S7.

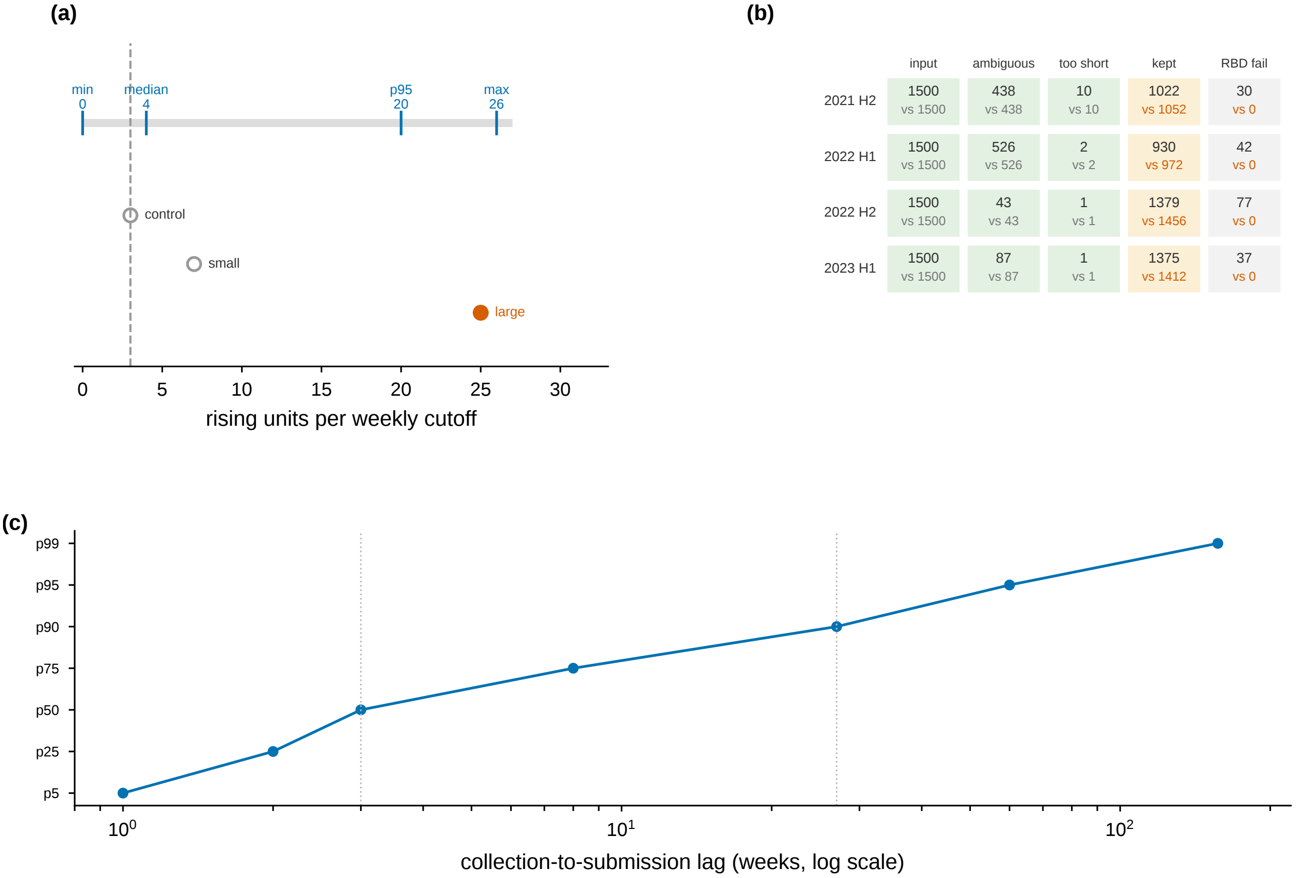



| | input | ambiguous | too short | kept | RBD fail |
|---|---|---|---|---|---|
| 2021 H2 | 1500<br>vs 1500 | 438<br>vs 438 | 10<br>vs 10 | 1022<br>vs 1052 | 30<br>vs 0 |
| 2022 H1 | 1500<br>vs 1500 | 526<br>vs 526 | 2<br>vs 2 | 930<br>vs 972 | 42<br>vs 0 |
| 2022 H2 | 1500<br>vs 1500 | 43<br>vs 43 | 1<br>vs 1 | 1379<br>vs 1456 | 77<br>vs 0 |
| 2023 H1 | 1500<br>vs 1500 | 87<br>vs 87 | 1<br>vs 1 | 1375<br>vs 1412 | 37<br>vs 0 |



#### Figure S6. Deployment cadence, alarm calibration and availability boundary.

**(a)** Rising-unit counts over 315 weekly cutoffs, summarised by min 0, median 4, p95 20 and max 26; the p95 operating point (20 units) corresponds to about 5%. The control week (2024-06-30: 3 rising of 111 evaluated units) and small injection (4 units ramped, 7 rising) stay silent; the large injection (22 units ramped, 25 rising) fires.

**(b)** Decision ledger for four real batches and four counters. Cells show the loop's `qc_report.json` value (first) against the ledger value (second): green cells match exactly, amber cells differ by exactly the RBD-extraction failures that the ledger does not re-execute (30 / 42 / 77 / 37), unexplained differences: 0.

**(c)** Collection-to-submission lag quantiles for 18,495,666 parseable records (one record had an unparseable date): median 3 weeks, p90 27 weeks, p95 60 weeks; 16.9% exceed 13 weeks.
